# Multiplexed Functional Assessment of *CARD11* Variants Reveals Context-Dependent Effects and Informs Clinical Interpretation

**DOI:** 10.64898/2026.12.05.771647

**Authors:** Nathan D. Camp, Ross Stewart, Jeffrey R. Stinson, Bayley Lindsay, Samantha Dawson, Nahum Smith, Silvia Casadei, Nick Moore, Capucine Picard, Paolo Palma, Gigliola Di Matteo, Douglas M. Fowler, Alan F. Rubin, Andrew L. Snow, Predrag Radivojac, Lea M. Starita, Richard G. James

## Abstract

Genetic testing has identified numerous variants associated with human disease, yet the functional consequences of many remain unknown. Multiplexed assays of variant effect provide a scalable approach to experimentally characterize genetic variants, but their application to genes with multiple disease mechanisms or context-dependent functions remains challenging. *CARD11* is an immune signaling scaffold protein in B and T cells in which pathogenic variants can cause disease through dominant-negative, loss-of-function, or gain-of-function mechanisms. Here, we used immune-SGE, saturation genome editing read out in immune cell contexts, to characterize thousands of *CARD11* variants across human primary T cells and lymphoma B cells, identifying both shared and context-specific functional effects. Variants with signaling-independent gain-of-function activity, including recurrent lymphoma variants, had diverse effects in T cells, ranging from gain-of-function to loss-of-function, and some were validated as dominant-negative. Analysis of *BCL10*, a downstream *CARD11* signaling partner, further revealed strong domain-specific differences in variant tolerance. We then calibrated *CARD11* functional scores separately by disease mechanism. Calibration against mechanism-matched truth sets enabled reclassification of 124 of 208 ClinVar variants of uncertain significance and classification of thousands of variants not yet observed clinically. Together, these findings demonstrate that incorporating cellular context and disease mechanism into calibration can improve the functional and clinical interpretation of variants in complex disease genes.

## Introduction

Genetic testing has transformed precision medicine by enabling the diagnosis and treatment of rare disease.^1^ Clinical sequencing now identifies rare variants faster than their effects can be interpreted, and most are returned as variants of uncertain significance (VUS).^2,3^ Because VUS largely cannot be used to guide clinical decision-making, they often create uncertainty for patients and clinicians and can delay diagnosis and treatment.^4^ Measuring variant function at a scale to generate evidence for variant classification can close this gap. This is especially important for genes such as *CARD11*, where variants cause different diseases through opposing mechanisms.

CARD11 and BCL10 are signaling proteins in immune cells that couple antigen receptor activation to NF-κB,^5^ JNK,^6^ and mTOR^7^ through assembly of the CARD11-BCL10-MALT1 (CBM) signaling complex (**Figure 1A**). Pathogenic variants in members of the CBM complex, most commonly those in *CARD11*, can alter signaling through multiple mechanisms, including gain-of-function (GOF), loss-of-function (LOF), or dominant-negative (DN) activity, resulting in a broad spectrum of immune disorders and hematologic malignancies (**Figure 1B**).^8,9^ Germline GOF variants in *CARD11* cause B-cell Expansion with NF-κB and T cell Anergy (BENTA),^10^ a congenital, polyclonal B cell lymphoproliferative disorder associated with an increased risk of B cell lymphoma, whereas somatic GOF variants in *CARD11* and *BCL10* are recurrently observed in diffuse large B-cell lymphoma (DLBCL).^11–13^ In T-cell malignancies, somatic CARD11 GOF variants are also associated with adult T-cell leukemia/lymphoma (ATLL).^14^ In contrast, heterozygous DN variants of *CARD11* are the primary cause of *CARD11*-associated atopy with dominant interference of NF-κB signaling (CADINS),^15,16^ whereas biallelic LOF variants in *CARD11* and *BCL10* can result in combined immunodeficiency^17,18^ or severe combined immunodeficiency.^19,20^

**Figure 1.**
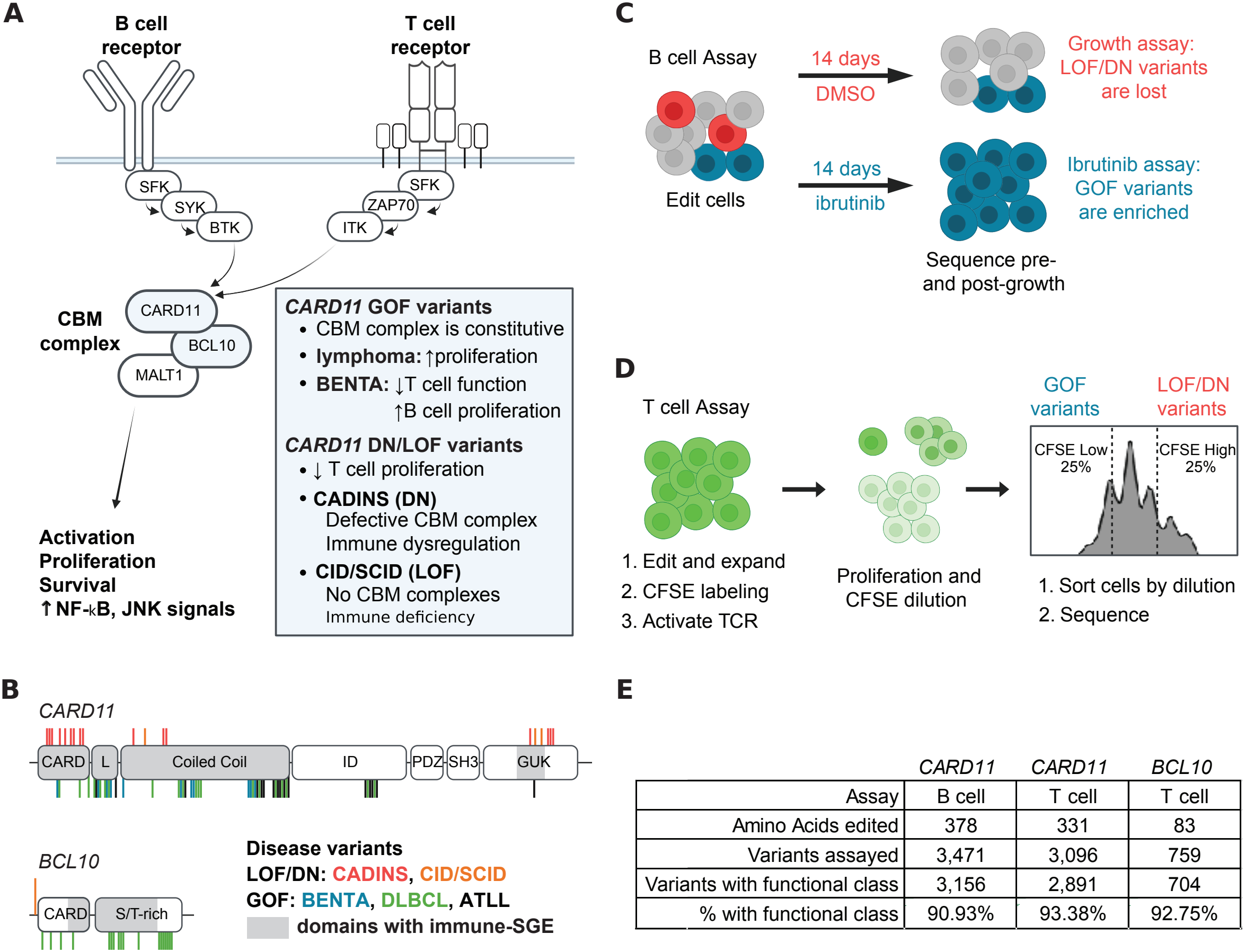
Immune-SGE for functional assessment of *CARD11* and *BCL10* variants. **(A)** Schematic of signaling downstream of the B cell and T cell receptors. Receptor activation promotes formation of the CBM complex, which drives signaling pathways required for lymphocyte activation, proliferation, and survival. *CARD11* gain-of-function (GOF) variants can promote constitutive CBM signaling and are associated with lymphoproliferative disorders, including B cell expansion in BENTA and lymphoma. In contrast, dominant-negative (DN) or loss-of-function (LOF) *CARD11* variants impair CBM signaling and are associated with immune dysregulation and immunodeficiency, including CADINS and CID/SCID. **(B)** *CARD11* and *BCL10* protein domain schematics showing SGE regions (shaded gray) and the positions of previously identified disease-associated variants. *CARD11* and *BCL10* disease variants include LOF/DN variants associated with CADINS and CID/SCID and GOF variants associated with BENTA, DLBCL, and ATLL. **(C)** Overview of the B cell functional assay. *CARD11*-edited TMD8 cells were cultured for 14 days in the absence or presence of ibrutinib. LOF/DN variants are depleted during growth in the absence of ibrutinib, whereas GOF variants are enriched during growth in the presence of ibrutinib. Variant abundance was determined by sequencing following selection. **(D)** Overview of the T cell functional assay. Edited primary T cells were expanded, labeled with CFSE, and stimulated through the TCR. Cells were sorted into CFSE-low and CFSE-high populations to identify variants that enhance or impair T cell proliferation, respectively. Variant abundance in each population was determined by sequencing. **(E)** Summary of immune-SGE coverage and variant classification for *CARD11* in the B cell and T cell assays and *BCL10* in the T cell assay.

Because the functional consequences of most *CARD11* variants cannot be reliably inferred from sequence alone, scalable experimental approaches are needed to determine whether individual variants impair or enhance CARD11 signaling to support clinical variant interpretation.

Multiplexed assays of variant effect enable simultaneous functional characterization of thousands of variants in a single experiment by linking genotype to phenotype through high throughput DNA sequencing.^21,22^ Saturation genome editing,^23^ which uses CRISPR-Cas9-mediated homology-directed repair (HDR) to install genetic variants directly into the genomic locus of the gene, allows variants to be evaluated under native conditions. We refer to SGE performed in immune cell contexts, using cloning-free reagents, with selection matched to immune cell function, as immune-SGE. We previously reported immune-SGE in the human DLBCL cell line TMD8, systematically characterizing variants within the CARD and LATCH domains of *CARD11*, and generating functional scores for over 2,500 coding variants.^24^ While this earlier study showed that a single cellular context can resolve both GOF and LOF variants, it did not test whether these effects hold in primary T cells where *CARD11-*associated disease also manifests, and covered only two of the domains in which disease-associated variants occur.

Here we expand on our previous work in two ways. First, because CARD11 functions in both B and T cells and pathogenic variants are associated with diseases affecting either or both cell types, we hypothesized that some variants would exhibit cell-type-specific functional effects. We extended immune-SGE into primary human CD4^+^ T cells, giving three selective conditions across two immune contexts: growth and ibrutinib selection in TMD8 cells, and TCR-driven proliferation in primary T cells. With these assays, we generated functional scores for more than 4,700 variants spanning the coiled-coil domain and a C-terminal hotspot within the membrane-associated guanylate kinase (MAGUK) domain of CARD11, as well as regions of its binding partner BCL10. Second, we combined functional data generated in this study with data from our previous study to calibrate functional scores in the context of distinct *CARD11* disease mechanisms. This mechanism-aware calibration enabled reclassification of VUS in ClinVar not only as benign or pathogenic, but pathogenic for a specific *CARD11*-related disease,^28^ and prospective classification of thousands of previously uncharacterized *CARD11* variants.

Because many clinically important genes cause distinct diseases through opposing mechanisms, this approach provides a general route to functional evidence in cases where a single assay and a single truth set cannot supply it.

## Results

### B cell assay that discriminates *CARD11* LOF and GOF variants

To compare *CARD11* variant function across B and T lymphocytes, we first applied immune-SGE in TMD8 cells, an activated B cell lymphoma line whose growth depends on constitutive B cell receptor signaling through *CARD11*.^24,29^ As we reported previously,^24^ LOF variants are depleted during growth under standard culture conditions whereas GOF variants, whose effects are masked by constitutive BCR signaling, are enriched when cells are treated with the BTK inhibitor ibrutinib (**Figure 1C**). Sequencing the pretreatment, DMSO-treated and ibrutinib-treated populations therefore resolves both LOF/DN and GOF variants within the same cellular context.

### Primary T cell assay for functional characterization of *CARD11* variants

Given that the clinical effects of *CARD11* and *BCL10* variants differ by cellular context, we next assessed variant function in primary CD4^+^ T cells. Both genes are required for TCR-induced proliferation,^30,31^ but their loss does not measurably reduce bulk expansion of polyclonal primary T cells,^31^ so we sorted on proliferation dye dilution (**Figure 1D**) rather than using the competitive growth design applied in TMD8 B cells. To test whether HDR-installed variants report on *CARD11* variant functions in T cells, we edited primary CD4^+^ T cells with a synonymous C49C variant, the GOF C49Y variant observed in DLBCL^13^ and BENTA,^32^ or a premature stop variant, C49Ter, and measured CFSE dilution 72 hours after CD3/CD28 crosslinking (**Figure S1**). As expected, the synonymous variant partially rescued proliferation relative to guide-only controls, consistent with the 5-15% editing efficiency, whereas the C49Ter variant did not. C49Y enhanced proliferation compared to the synonymous control. This assay therefore distinguishes LOF and candidate GOF CARD11 variants in primary T cells by TCR-dependent proliferation.

### Immune-SGE of *CARD11* and *BCL10*

Using these complementary assays, we next performed immune-SGE on two regions within *CARD11* where pathogenic variants have been reported (**Figure 1B**): the coiled-coil and latch domains (amino acids 120-456), where DN variants cause CADINS,^16^ GOF variants cause BENTA^10^ and GOF variants are seen in DLBCL^12,13^ and ATLL,^14^ and a C-terminal region within the MAGUK domain (amino acids 837-927), which harbors germline variants associated with CADINS^33,34^, and several regions within *BCL10* (**Figure S2)**. The repair template libraries encoded all possible single nucleotide variants (SNVs) across the targeted regions, including up to 4 nucleotides in the intronic regions adjacent to splice junctions. We observed HDR rates for each region between 5% and 55% (**Figure S2**). In total we assessed 3,096 *CARD11* and 759 *BCL10* variants in the T cell assay and 3,471 *CARD11* variants in the B cell assay (**Figure 1E**). Variant abundance before and after selection was quantified by sequencing and used to generate functional scores and assign each variant to five functional categories (**see methods and Figure S3**). The majority of variants were classified as functionally normal or likely functionally normal (71-74%), and a smaller but substantial fraction were functionally abnormal or likely functionally abnormal (18-22%). GOF-like scores, which we could only classify as outliers from the synonymous distribution, were less numerous: 5.8% of *CARD11* variants in the T cell assay, 2.1% in the TMD8 growth assay and 7.8% in the ibrutinib assay (2.5% expected by chance). A complete list of variants, sequencing counts, and functional scores for each assay is provided in **Tables S1, S2, and S3**. Combined, these assays enabled systematic classification of more than 4,700 *CARD11* and *BCL10* variants, identifying functionally abnormal variants that act through GOF or LOF. Because the assays are independent, using different cell types and selective conditions, the same variant can be abnormal in both directions.

### Immune-SGE of *CARD11* in B and T cells identifies LOF variants

To assess the functional effects of *CARD11* variants, we generated immune-SGE variant score distributions using the primary T cell and TMD8 assays (**Figures 2A and 2B, respectively**). In both assays, the large majority of variants, including nearly all synonymous variants and most missense variants, scored close to zero, consistent with wild type-like function. A minority of variants fell into a distinct low scoring mode, which was strongly enriched for nonsense and canonical splice site variants. To classify variants in each assay, we fit Gaussian Mixture Models to the synonymous and nonsense distributions, which served as reference populations for functionally normal and LOF classes (**Figure S3**). Each variant was assigned to one of five categories, functionally normal, likely functionally normal, indeterminate, likely functionally abnormal or functionally abnormal based on its probability of belonging to each reference distribution.

**Figure 2.**
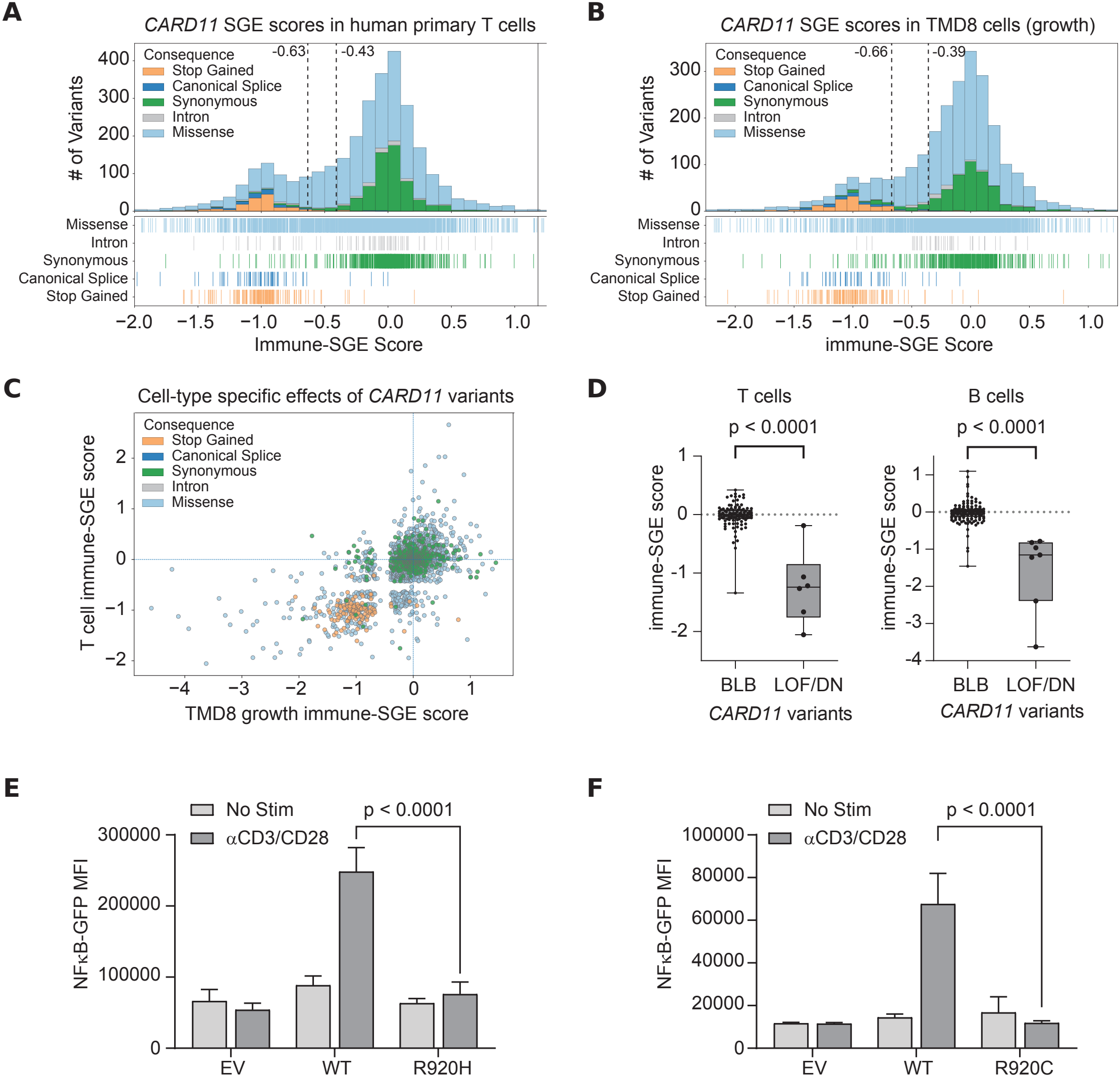
*CARD11* LOF variants are identified in both T- and B-cell models. (A-B) Distribution of *CARD11* immune-SGE scores in **(A)** primary human CD4+ T cells and **(B)** TMD8 B cells under growth conditions. Variants are colored by consequence, including stop gained, canonical splice, synonymous, intronic, and missense variants. Rug plots indicate the individual SGE scores for each variant by consequence. Dashed vertical lines mark the immune-SGE score boundaries: left (functionally abnormal or likely functionally abnormal) and right (functionally normal or likely functionally normal). **(C)** Comparison of *CARD11* SGE scores for variants assayed in both TMD8 and primary T-cell models. TMD8 growth SGE scores are plotted against T-cell SGE scores, with variants colored by sequence consequence. **(D)** Comparison of SGE scores for benign/likely benign (B/LB) and pathogenic LOF/DN *CARD11* variants in the T-cell and B-cell assays. Individual variants are shown with box plots indicating the distribution of SGE scores. P values were determined using a two-tailed Mann-Whitney test. **(E** and **F)** Quantification of the mean fluorescence intensity (MFI) of GFP expression in NFkB reporter Jurkat cells transfected with empty vector (EV), wild-type *CARD11* (WT), R920H (E) or R920C (F) variants. Bars represent the mean ± SD from n = 3 independent experiments. P values were determined by two-way ANOVA with Dunnett’s multiple comparisons correction, comparing each variant with WT within each condition.

While we expect that most functionally abnormal missense variants have a direct impact on protein function, it is possible that some variant functional effects can be explained by low expression due to abnormal splicing or other transcriptional mechanisms. To test this we compared the relative levels of each variant from mRNA extractions to the relative levels within the corresponding gDNA sample (**Figure S4 and Table S4**). As expected, we observed low counts of nonsense and canonical splice variants in both the RNA and gDNA samples that correlated with reduced SGE score, likely due to nonsense mediated decay^35^ and aberrant splicing,^36^ respectively. We did not observe correlations between missense variant RNA abundance and SGE score, suggesting that the functional effects observed for nearly all missense variants are not caused by low expression levels.

We next compared functional classifications between the two assays (**Figure 2C**). Previously characterized pathogenic LOF/DN *CARD11* variants were correctly classified as functionally abnormal in both assays, including the missense variants R187P^16^ and L194P,^15^ nonsense variants Q226Ter^37^ and Q265Ter,^38^ and the splice variant c.1143+1G>A^39^ (**Figure 2D**). More broadly, of 175 nonsense and canonical splice-site variants, 89.1% (156/175) were classified as functionally abnormal in both assays. Missense variant concordance depended strongly on degree of variant effect. Among missense variants classified as functionally abnormal in at least one assay, those scoring below or equal to the median nonsense variant in their respective assay were classified as functionally abnormal in both assays 62.7% of the time (133/212). In contrast, missense variants higher than this threshold were classified as functionally abnormal only 14% (34/242) of the time. Irrespective of the magnitude of the functional effect in these assays, variants classified as functionally normal and functionally abnormal in both assays were distributed throughout the coiled-coil domain (**Figure S5A**), whereas assay-discordant variants were not entirely uniform. Notably, residues 300-330 showed a higher rate of T cell-specific functionally abnormal variants (**Figure S5B**; 15.5% versus 4.4% background, chi-square p = 2.3 x 10^-10^), raising the possibility of cell type-specific effects in this region. However, overall functional scoring in these assays showed substantial concordance (Pearson r = 0.62). These results show that both assays reliably identify high-confidence LOF variants, including known pathogenic variants.

Given the strong concordance between assays for high-confidence LOF variants, we solely used the TMD8 assay for characterization of LOF variants in the MAGUK domain, a C-terminal region reported to harbor pathogenic variants and implicated in CARD11 clustering and NF-κB signaling.^40,41^ This relatively understudied region harbors both somatic GOF variants observed in ATLL^14^ and DLBCL^42^, and germline LOF/DN variants associated with CADINS, including R891Ter^33^ and R920L,^34^ suggesting it may harbor variants with opposing effects on CARD11 activity. Despite multiple lymphoma-associated variants in this region, we classified only one of the nine previously reported variants we tested, F902C, as GOF, suggesting that lymphoma association alone is not sufficient to infer constitutive activation. R891Ter was classified as functionally abnormal, along with 87 functionally abnormal missense variants in this region, which were largely absent between residues 855 and 890 and enriched toward the edges.

Of the functionally abnormal variants in this region, two variants at residue 920 were recently identified in patients presenting with CADINS-like clinical phenotypes. In an independent assay, both R920C and R920H demonstrated LOF activity in a Jurkat cell reporter assay (**Figures 2E, 2F, and S6A**). Together, these results indicate that the C-terminal MAGUK region is predominantly associated with LOF, and that immune-SGE in primary T cells and TMD8 cells reliably identifies both previously characterized and novel LOF/DN variants in *CARD11*.

### Immune-SGE in T cells identifies *BCL10* LOF variants

To test whether the human primary T cell assay could generalize beyond *CARD11*, we applied it to BCL10, a factor downstream of CARD11, which is similarly required for TCR-induced T cell proliferation. To evaluate whether immune-SGE-derived functional scores were predictive of patient variant classifications across *BCL10*, we selected several distinct regions spanning the gene for interrogation by immune-SGE, together encompassing 83 amino acids. Using the T cell proliferation assay coupled with Illumina sequencing, we generated functional scores for 759 *BCL10* variants (**Figure 1E** **and Table S2**). Similar to *CARD11*, nonsense and synonymous variants formed clearly separable distributions (**Figure 3A**), allowing us to apply the same classification framework used for *CARD11* variants. Overall, 146 *BCL10* variants (19.2%) were classified as functionally abnormal or likely functionally abnormal, whereas 558 variants (73.5%) were classified as functionally normal or likely functionally normal. Consistent with the established role of the CARD domain in initiating CBM complex assembly and NF-κB activation,^43^ functionally abnormal missense variants were enriched within the CARD domain, whereas the C-terminal region exhibited greater tolerance to missense variation (**Figure 3B and 3C**). Synonymous and nonsense variants exhibited comparable score distributions in both domains, indicating that assay performance and the effects of neutral and truncating variants were similar across the assayed regions.

**Figure 3.**
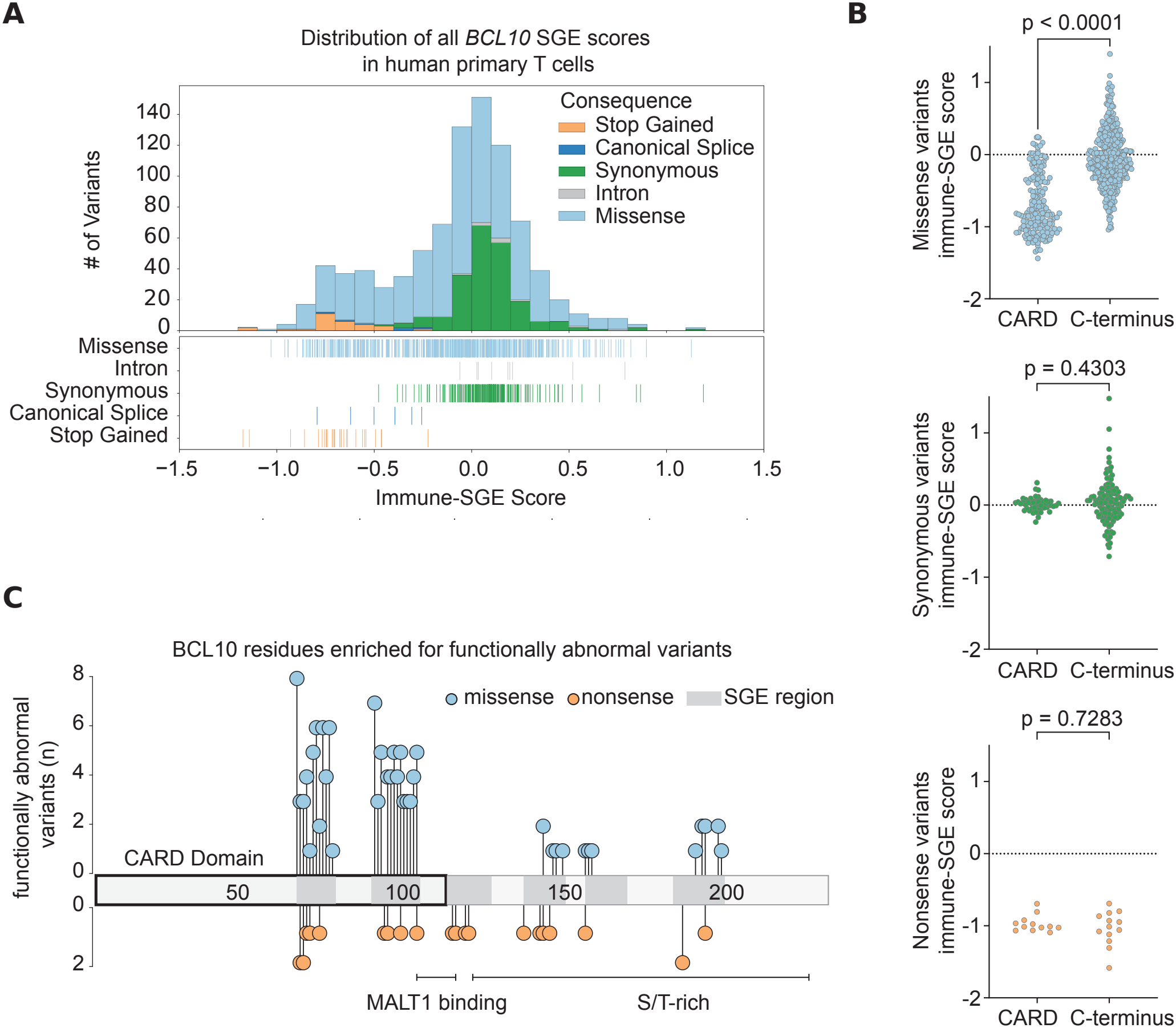
Functional assessment of *BCL10* variants in primary human T cells. **(A)** Distribution of *BCL10* immune-SGE scores in primary human T cells. Variants are colored by sequence consequence, including stop gained, canonical splice, synonymous, intronic, and missense variants. Rug plots indicate individual SGE scores for each variant by consequence. **(B)** Comparison of SGE scores for variants within the *BCL10* CARD domain and C-terminal region. Individual variants are colored by sequence consequence as in figure A. P values were determined using a two-tailed Mann-Whitney test. **(C)** Distribution of *BCL10* residues containing functionally abnormal variants across the assayed regions. The number of functionally abnormal missense variants identified at each amino acid position is plotted above the BCL10 protein schematic, and nonsense variants are shown below. Shading indicates regions targeted by SGE. The CARD domain, MALT1-binding region, and serine/threonine-rich (S/T-rich) region are indicated.

Previously reported *BCL10* variants associated with lymphoma span both the N-terminal CARD domain as well as the C-terminal half comprising an unstructured domain and a Serine/Threonine rich domain.^11^ Among known lymphoma-associated variants tested in our assay, P76T^11^ within the CARD domain was classified as functionally abnormal; because P76T does not activate NF-κB signaling,^11^ or promote proliferation in our assay, its occurrence in lymphoma may reflect a passenger event rather than a pathogenic driver. Notably, 14 of 17 nonsense variants in the C-terminal half were also classified as functionally abnormal or likely functionally abnormal, including T140Ter, a variant previously shown to increase NF-κB signaling and promote BCL10 aggregation.^11^ The discordance between T140Ter’s established GOF activity and its LOF classification in our assay suggests that some CBM variants driving signaling through mechanisms such as constitutive aggregation may nonetheless impair TCR-dependent proliferation. Together, these results demonstrate that immune-SGE in human primary T cells can robustly identify LOF variants in both *CARD11* and *BCL10*, while also highlighting potential limitations of the T cell assay for detecting GOF *BCL10* variants.

### Ibrutinib-based immune-SGE identifies *CARD11* GOF variants with diverse T cell phenotypes

To identify *CARD11* variants with increased function in B cells, we performed immune-SGE in TMD8 cells cultured in the presence of ibrutinib. In contrast to the TMD8 growth assay, the synonymous and nonsense variant distributions overlapped considerably in the ibrutinib assay (**Figure 4A**), consistent with ibrutinib-mediated growth inhibition of cells with normal CARD11 function. A subset of missense variants exhibited high SGE scores, consistent with GOF activity that supports signaling in the absence of upstream BCR signaling (**Figure 4A**).

**Figure 4.**
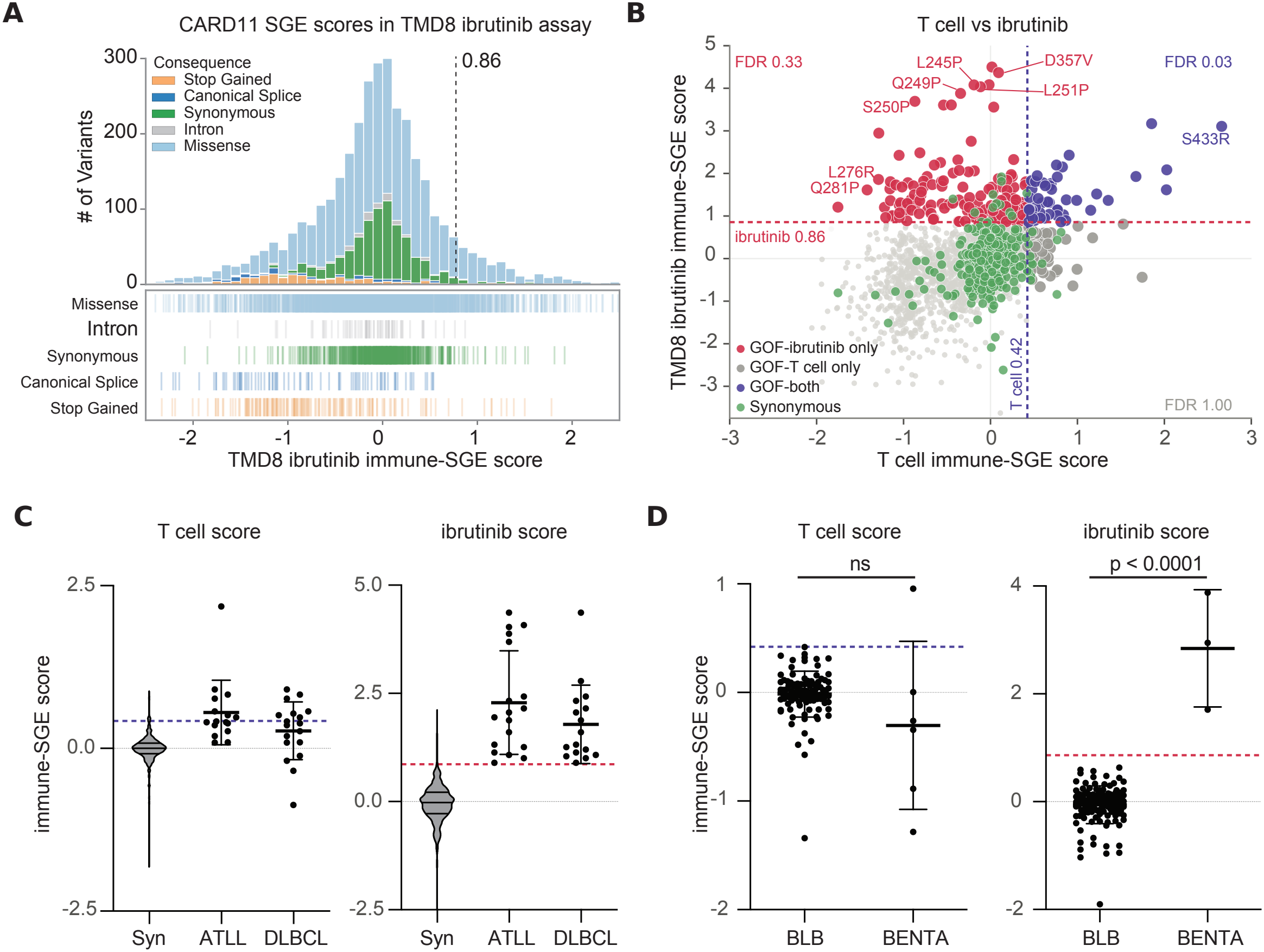
Ibrutinib-based immune-SGE identifies *CARD11* GOF variants with diverse T cell phenotypes. **(A)** Distribution of *CARD11* SGE scores in TMD8 cells following ibrutinib selection. Variants are colored by sequence consequence (stop gained, canonical splice, synonymous, intronic, missense), and rug plots show individual variants. The dashed vertical line marks the GOF threshold for the ibrutinib assay, defined as the 97.5th percentile of synonymous variant scores. **(B)** Comparison of primary T cell and TMD8 ibrutinib SGE scores. Dashed lines indicate GOF thresholds, defined as the 97.5th percentile of each assay’s synonymous variants (T cell 0.42, ibrutinib 0.86). Variants are colored by whether they exceed the threshold in the ibrutinib assay only, the T cell assay only, or both. Variants exceeding neither threshold are shown in gray. **(C)** SGE scores in the T cell and ibrutinib assays for synonymous variants (n = 494) and COSMIC-recurrent DLBCL (n = 18) and ATLL (n = 16) variants. Disease variant scores are the mean of all nucleotide changes encoding the same protein change. Dashed lines indicate the GOF thresholds. All DLBCL and ATLL variants exceeded the ibrutinib threshold, compared with 7 of 18 DLBCL and 7 of 16 ATLL variants in the T cell assay. **(D)** SGE scores for BENTA-associated and benign/likely benign (B/LB) variants in the T cell (BENTA n = 6, B/LB n = 99) and ibrutinib (BENTA n = 3, B/LB n = 133) assays. P values were determined using a two-tailed Mann-Whitney test.

Because synonymous variants provide the neutral reference in each assay, we defined GOF thresholds as the 97.5th percentile of each assay’s synonymous distribution (T cell 0.42, ibrutinib 0.86, TMD8 growth 0.60). Of the 2,083 non-synonymous variants scored in all assays, 216 exceeded the ibrutinib threshold and 102 exceeded the T cell threshold, with 48 exceeding both (**Figure 4B**). We next estimated false discovery rates for each category of call from the fraction of synonymous variants falling into that category (**Figure S7A**). Calls in the ibrutinib assay were enriched for true GOF (**Figure 4B**, ibrutinib only FDR = 0.33, both assays FDR = 0.03), whereas the 54 T cell only GOF calls were no more numerous than expected from synonymous variants (**Figure 4B**, FDR = 1.00). Consistent with our prior work,^24^ GOF calls in the ibrutinib assay exhibited modestly increased scores in the TMD8 growth assay, but only a small percentage (16/216) exceeded the growth threshold, and, like the T cell assay, growth only calls were no better than synonymous variants (**Figure S7B**). Neither the T cell nor the TMD8 growth assay alone could resolve *CARD11* GOF variants. Thus, GOF *CARD11* variants were most clearly resolved using the ibrutinib assay.

We next examined variants recurrently reported in the Catalog Of Somatic Mutations In Cancer (COSMIC) database^44^ in DLBCL (n = 18) and ATLL (n = 16). All of these exceeded the ibrutinib GOF threshold, compared with many fewer exceeding the T cell GOF threshold (**Figure 4C**).

We also examined BENTA-associated *CARD11* variants. All three BENTA variants scored in the ibrutinib assay exceeded the threshold, compared with none of the benign or likely benign variants reported in ClinVar (p < 0.0001), whereas the BENTA variants were not significantly different than benign variants in the T cell assay (**Figure 4D**). Given the impaired T cell responsiveness previously observed in BENTA patient cells,^10^ variants with GOF behavior in the ibrutinib assay showing reduced function in T cells may reflect natural BENTA biology. Overall, of the 207 missense variants called GOF in the ibrutinib assay, 48 (23%) were also GOF in the T cell assay, 33 (16%) were functionally abnormal, and another 126 (61%) were functionally normal or indeterminate (see **Figure 4B**, **Table S5**), indicating that *CARD11* GOF variants exhibit a spectrum of T cell phenotypes. Importantly, the ibrutinib GOF variants were not evenly distributed along the coiled-coil domain: between residues 250 and 280, we observed a higher than expected frequency of GOF (28%), relative to 9% elsewhere (Fisher’s exact test, p = 2 x 10^-12^). The concentration of GOF variants with a spectrum of T cell effects prompted us to examine their functional properties in more detail.

### Ibrutinib GOF *CARD11* variants with DN activity

Notably, several variants within the cluster of ibrutinib GOF variants between residues 250 and 280 were classified as functionally abnormal in the TMD8 growth assay, the T cell assay, or both (**Figure 5A**). These included S250P, a recurrent activating somatic variant in DLBCL,^12^ which scored as GOF in the ibrutinib assay but as functionally abnormal in both the growth and T cell assays. Given the unexpected dual nature of variants like these, we sought to further validate their functional effects in an independent system.

**Figure 5.**
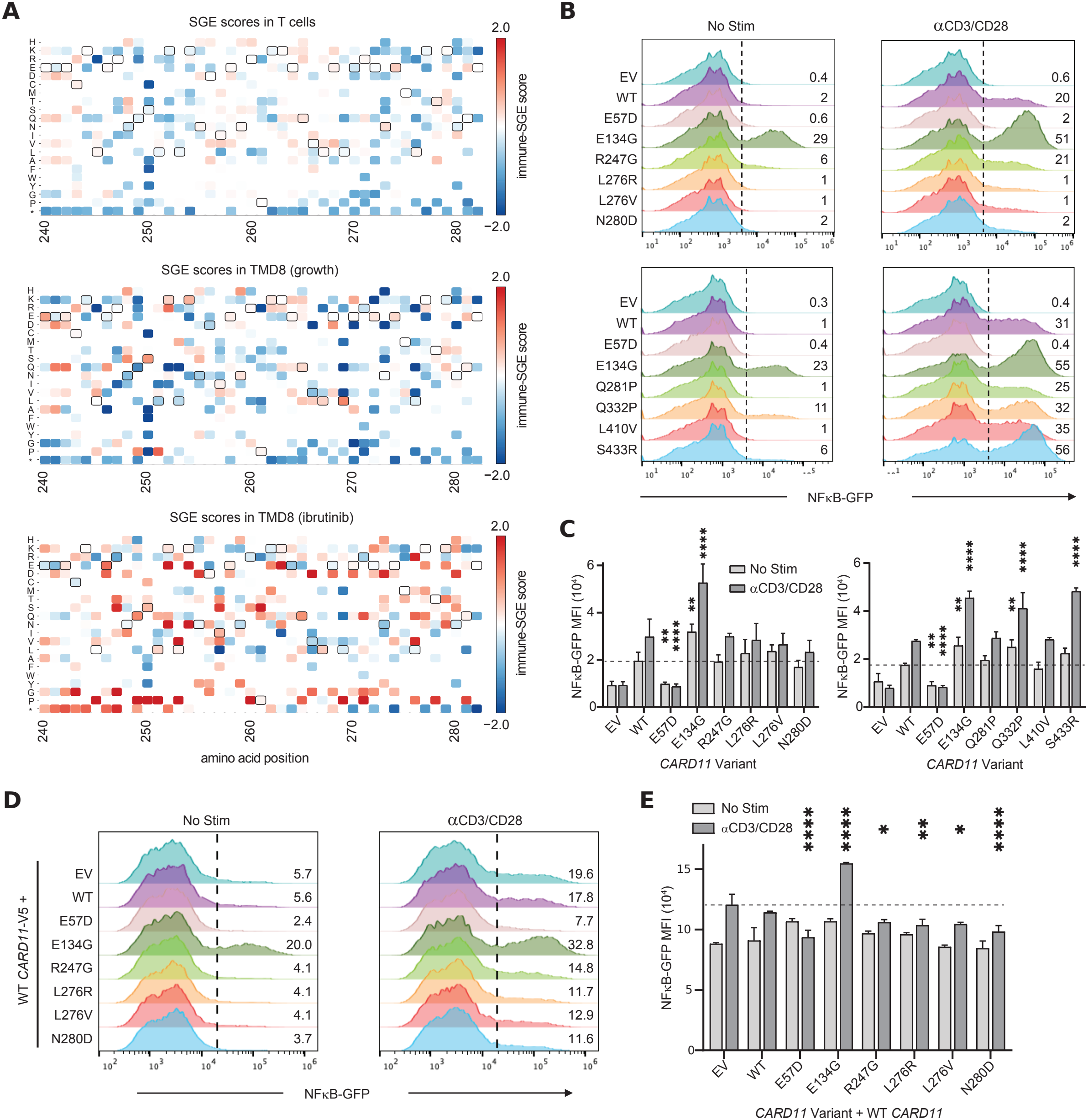
*CARD11* variants display context-dependent functional effects across T- and B-cell models. **(A)** Heatmaps of *CARD11* SGE scores across the indicated region in primary T cells, TMD8 cells under growth conditions, and TMD8 cells following ibrutinib selection. Columns represent *CARD11* amino acid positions and rows indicate the resulting amino acid substitution or stop-gained variant. SGE scores are indicated by color. Outlined variants indicate the endogenous amino acid at each position. **(B)** Representative flow cytometry histograms of NF-κB-driven GFP expression in *CARD11*-deficient JPM50.6 Jurkat cells expressing the indicated *CARD11* variants in the absence of stimulation (No Stim) or following anti-CD3/CD28 stimulation. Dashed lines indicate the GFP-positive gate. Values indicate the percentage of GFP positive cells. EV, empty vector; WT, wild-type *CARD11*. **(C)** Quantification of the mean fluorescence intensity (MFI) of GFP from experiments shown in (B). Bars represent the mean ± SD from n = 3 independent experiments. P values were determined by two-way ANOVA with Dunnett’s multiple comparisons correction, comparing each variant with WT within each condition. **(D)** Representative flow cytometry histograms of NF-κB-driven GFP expression in JPM50.6 cells co-expressing WT *CARD11* and the indicated *CARD11* variants, with or without anti-CD3/CD28 stimulation. Dashed lines indicate the GFP-positive gate, and values indicate the percentage of GFP-positive cells. **(E)** Quantification of the mean fluorescence intensity (MFI) of GFP from experiments shown in (D). Bars represent the mean ± SD from n = 3 independent experiments. P values were determined by two-way ANOVA with Dunnett’s multiple comparisons correction, comparing each variant with WT within each condition. *p < 0.05, **p < 0.01, and ****p < 0.0001.

We selected variants exhibiting this dual phenotype, including L276R, L276V, and N280D, for further analysis. As a comparison, we chose R247G, a variant that was GOF in the ibrutinib assay but not classified as functionally abnormal in the TMD8 growth or T cell assays. Full-length *CARD11* expressing each variant was transfected into *CARD11*-deficient Jurkat T cells expressing an NF-κB-GFP reporter, with E134G and E57D as GOF and DN controls, respectively (**Figures 5B, 5C, S6B, and S6C**).^16^ Cells were cultured in the absence or presence of anti-CD3/28 to activate T cell receptor signaling. L276R, L276V, and N280D exhibited activity comparable to wild-type (WT) CARD11 both in the presence or absence of anti-CD3/28 stimulation, suggesting that these variants do not exhibit complete LOF. R247G showed a trend toward increased activity, although this difference did not reach statistical significance. We additionally tested Q281P, Q332P, L410V, and S433R. Q332P and S433R showed GOF activity in the Jurkat assay, whereas Q281P and L410V were comparable to WT.

To determine whether the variants are dominant negative, we next co-expressed each *CARD11* variant with WT *CARD11* in the Jurkat reporter cells (**Figures 5D and 5E**) . Compared with cells expressing WT *CARD11* alone, co-expression of R247G, L276R, L276V and N280D resulted in reduced reporter activity, although the magnitude of inhibition was less pronounced than that observed with the established DN control E57D.^15^ These results indicate that variants in or near this region can retain signaling activity when expressed alone while interfering with WT CARD11 function when co-expressed, suggesting that their functional consequences depend on both signaling context and the presence of WT *CARD11*.

### Mechanism-aware calibration of *CARD11* immune-SGE scores enables VUS reclassification

To make immune-SGE scores usable as functional evidence in the American College of Medical Genetics and Genomics and the Association for Molecular Pathology (ACMG/AMP) framework, we calibrated them with the Experimental score CALIBRator (ExCALIBR), a gene-based calibration method which converts a functional score into evidence points based on how well the assay separates pathogenic from benign truth set variants.^27^ For this purpose we combined our TMD8 data with those of Meitlis et al,^24^ an immune-SGE that covered the LATCH and CARD domains, which increased the number of BENTA variants in the truth set, and normalized and analyzed the combined dataset together (**Table S6**). The growth assay served as LOF/DN evidence and the ibrutinib assay as GOF evidence. Truth set variants comprised ClinVar benign/likely benign (B/LB) variants (n = 156), together with CADINS (n = 23), and BENTA (n = 6) variants assigned (**Table S6**) using a variant-by-variant evidence assessment that excluded functional data.^1^ These sets were fixed prior to calibration.

Calibration against ClinVar pathogenic/likely pathogenic (P/LP) versus B/LB variants provided little evidence (**Figure 6A-B, top panels**), which is consistent with prior results showing that the Meitlis data^24^ calibrated poorly with ExCALIBR when using ClinVar benchmarks.^26,27^ The ClinVar P/LP variants are not consistently annotated by disease mechanism and likely include LOF/DN and GOF variants, and importantly no single assay captures both, which likely contributed to this failure in calibration. In contrast, calibration against truth set variants matched to each assay provided much stronger evidence points throughout the variant set (**Figure 6A-B, bottom panels; Table S7**). The growth assay reached +3 points for 16 of 23 CADINS variants, while the ibrutinib assay reached +4 points for 3 of 6 BENTA variants, with strong evidence for many benign variants in both assays. These results show that calibration provides substantially increased evidence strength when leveraging mechanism-aware assays and truth set data.

**Figure 6.**
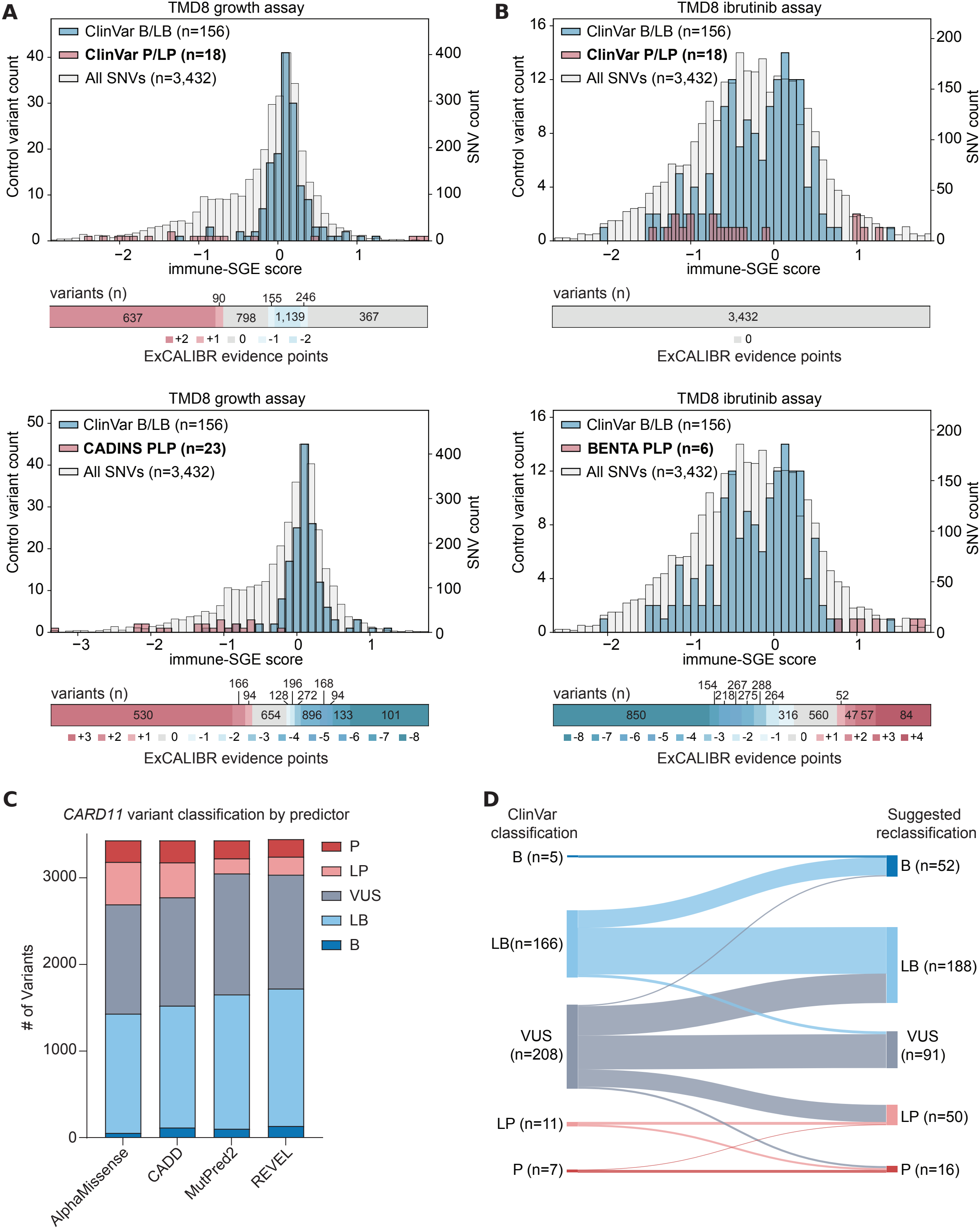
*CARD11* functional scores inform variant interpretation and reclassification. **(A)** Calibration of *CARD11* loss-of-function (LOF) evidence using TMD8 growth immune-SGE scores. Top, distributions of ClinVar pathogenic/likely pathogenic (P/LP) and benign/likely benign (B/LB) variants (n = 18 and 156). Bottom, distributions of clinically identified CADINS variants (n =23) and B/LB variants (n = 156) defined by variant-by-variant evidence assessment that excluded functional data. ExCALIBR-derived functional evidence intervals are shown below each distribution, with the number of variants within each interval indicated. **(B)** Calibration of *CARD11* gain-of-function (GOF) evidence using TMD8 ibrutinib immune-SGE scores. Top, distributions of ClinVar P/LP and B/LB variants; ExCALIBR calibration using these groups did not provide functional evidence points for this assay. Bottom, distributions of clinically identified BENTA variants (n = 6) and B/LB variants (n = 156). ExCALIBR-derived functional evidence intervals and the number of variants within each interval are indicated. Panels A and B count distinct protein variants. **(C)** Comparison of *CARD11* variant classifications obtained by combining ExCALIBR-derived functional evidence with the indicated computational variant effect predictors. Stacked bars indicate the number of variants classified as benign, likely benign, VUS, likely pathogenic, or pathogenic. **(D)** Sankey diagram showing changes from existing ClinVar classifications to suggested classifications following incorporation of functional evidence for 397 ClinVar SNVs, including calibration controls. Where both calibrations provided evidence, ibrutinib (GOF) evidence took precedence over growth (LOF) evidence. Ribbon width represents the number of variants transitioning between classification categories.

To combine functional evidence with computational predictors, we added each of four variant effect predictors to the ExCALIBR functional evidence and compared the resulting classifications (**Figure 6C**): CADD^45^ (Combined Annotation-Dependent Depletion), REVEL^46^ (Rare Exome Variant Ensemble Learner), AlphaMissense,^47^ and MutPred2^48^ (Mutation Predictor 2). AlphaMissense and MutPred2 incorporate protein structure and are expected to be reliable only where structure is reliably resolved, which for *CARD11* is largely limited to the CARD domain.^9^ CADD does not depend on structure, scores all SNVs including nonsense and splice variants, and leaves fewer VUS than REVEL (**Figure 6C**). We therefore selected CADD for subsequent analyses.

To demonstrate the clinical utility of incorporating functional scores, we evaluated 397 ClinVar SNVs by combining ExCALIBR functional evidence with other ACMG/AMP evidence and CADD predictions (**Figure 6D** **and Table S8**). Of the 208 ClinVar VUS, which include calibration control variants that overlap with the ClinVar set, 124 were reclassified (76 to B/LB and 48 to P/LP). To facilitate future clinical interpretation, we also prospectively classified 3,432 *CARD11* SNVs (**Table S9**): 117 (3.4%) as benign, 1,410 (41.1%) as likely benign, 1,249 (36.4%) as VUS, 402 (11.7%) as likely pathogenic, and 254 (7.4%) as pathogenic. Together, these results show that calibrating functional evidence separately by disease mechanism substantially improves evidence strength and variant interpretation for *CARD11*, resolving 124 of 208 ClinVar VUS and enabling prospective classification of variants before they are observed clinically.

## Discussion

Here we used immune-SGE in human primary T cells and TMD8 lymphoma cells to enable systematic comparison of *CARD11* variant function across cellular and signaling contexts. We used these assays to measure LOF and GOF activity of thousands of *CARD11* and *BCL10* variants, revealing context and domain specific effects. By calibrating the functional data from these separate assays with ExCALIBR using mechanism-specific truth set controls, we substantially improved clinical interpretation of *CARD11* variants, including variants assigned as VUS in ClinVar. Together, these studies reveal both broadly conserved and context-dependent effects of *CARD11* variation and establish a framework for translating these functional effects into disease-specific evidence for variant interpretation.

Clinically defined *CARD11* LOF variants including those found in CADINS and autosomal recessive *CARD11* deficiency^9,49^ were robustly scored as functionally abnormal in our assays, with substantial concordance between the B and T cell platforms. Beyond recovering known pathogenic alleles, we classified several new LOF variants that have since been found in patients, including the novel R920 CADINS variants, adding to a small but growing set of individually confirmed LOF/DN alleles in the literature.^15,24,49,50^ These variants, like previously reported LOF and DN alleles,^51^ are distributed across nearly the entire length of *CARD11*. Our assay format, however, scores only loss of signaling and cannot by itself distinguish a simple LOF allele from a DN. A recent case report showing a compound heterozygous LOF/hypomorphic^34^ pairing produced a CADINS-like phenotype despite each having negligible DN activity in isolation. These data highlight that the inheritance pattern and clinical phenotype, supported by functional scoring and classification, are critical for distinguishing pathogenicity via the LOF versus DN mechanism. This distinction carries direct relevance since the atopy in CADINS is treatable using dupilumab in several confirmed germline CADINS individuals,^50,52^ and is now recommended as part of CADINS management.

Variant effects were context-dependent, and in some cases this extended to the disease mechanism itself. S250P, a recurrent and well-characterized activating somatic mutation in DLBCL^12^, was classified as GOF in ibrutinib-treated B cells, but as LOF in both the TMD8 growth and primary T cell assays. This same duality was observed for other variants clustered around residue S250, which similarly showed GOF activity in ibrutinib-treated B cells alongside LOF or negligible activity in both the TMD8 growth and primary T cell assays. Previous studies have demonstrated that S250P and L251P constitutively bind BCL10 in the absence of upstream signaling,^53^ though by our reading of the reported data, more weakly than wild-type CARD11 following receptor activation. We predict that this weak constitutive BCL10 binding does not enhance endogenous antigen receptor signaling and may instead interfere with wild-type CARD11, consistent with the DN activity we observed in neighboring variants. When BCR signaling is suppressed, however, such as during treatment with ibrutinib, these variants may retain sufficient activity to promote cell survival, potentially reducing the effectiveness of BTK-targeted therapies.

While many potentially GOF *CARD11* variants have been identified in lymphoma, the functional consequences of many remain unknown, making it difficult to distinguish disease-associated from passenger mutations.^9^ Within the C-terminal MAGUK region, which is not otherwise recognized as a hotspot for lymphoma-associated *CARD11* variants, only one of nine previously reported lymphoma variants that we tested, F902C,^54^ was classified as GOF in the TMD8 ibrutinib assay. Although lymphoma variants that were recurrent in COSMIC were classified as GOF in the ibrutinib assay, several other lymphoma-associated variants, including some within the coiled-coil domain, were not classified as GOF. Additionally, because the T cell assay measures effects on TCR responsiveness rather than constitutive activity, GOF calls in the two assays are not equivalent, and the spectrum of growth and T cell phenotypes among ibrutinib GOF variants suggests, as others have posited,^55^ that multiple, at least partially distinct, mechanisms underlie *CARD11* GOF activity. Given the substantial somatic mutational burden of both ATLL and DLBCL, with individual tumors harboring dozens to hundreds of mutations,^56,57^ many singleton *CARD11* variants are likely to be passenger mutations. Our findings highlight the utility of functional assays for distinguishing definitive GOF variants in uncharacterized somatic sequencing data.

This same challenge extends beyond the primary tumor to acquired drug resistance. *CARD11* GOF variants are a recurrent, functionally validated mechanism of resistance to BTK inhibitors,^58^ and to BCL2 inhibitors in combination regimens,^59^ in MCL, DLBCL, and other B-cell malignancies.^60^ These resistance-associated variants are distributed across the LATCH, coiled-coil, and more C-terminal regions,^60–62^ including G123S, G123D, G126D, K215M, D230N, R235P, and R179Q, and, with the exception of G126D, E626K and R337Q, which were not scored in the ibrutinib assay, each was classified as GOF. This concordance suggests that a saturation functional map of *CARD11* could help anticipate or track resistance to BTK- and BCL2-targeted therapy as it emerges clinically, complementing its role in resolving the pathogenicity of germline and somatic variants.

In addition to *CARD11*, we demonstrated the utility of the primary T cell assay for assessing variant function in *BCL10*, a core component of the CBM complex. Consistent with its role in mediating interaction with CARD11,^63^ the BCL10 CARD domain was substantially less tolerant of missense variation than the C-terminal region, where most missense variants retained normal function, demonstrating that the assay recapitulates known BCL10 structure-function relationships.^63,64^ However, despite the C-terminal region harboring most known lymphoma-associated *BCL10* variants, nearly all of which are nonsense or frameshift alleles,^11^ our T cell assay classified nonsense variants as LOF rather than GOF, consistent with truncation-driven mechanisms impairing TCR-dependent proliferation. We did not apply the ibrutinib assay, our GOF readout for *CARD11*, to *BCL10* because of the limitation described below.

An important application of scalable functional assays is the interpretation of VUS. Under the ACMG/AMP framework,^1^ functional evidence is combined with clinical, segregation, population and other genetic evidence, each assigned a defined strength, to reach a final variant classification. To translate functional scores into this framework, we used ExCALIBR^27^ to calibrate assay scores to ACMG/AMP functional evidence points. A limitation of functional calibration approaches is their dependence on known pathogenic and benign control variants.^25^ By combining the TMD8 data generated here with our previous dataset, we had a larger set of pathogenic and benign control variants available for calibration than in the primary T cell assay. *CARD11* presents an additional challenge because pathogenic variants can act through opposing functional mechanisms that lead to distinct diseases, requiring functional evidence to be interpreted in the context of the relevant disease mechanism. For genes such as *BRCA1* and *BARD1*, in which disease-associated variants predominantly act through LOF, a single functional readout can capture the primary pathogenic mechanism.^22,65,66^ In contrast, genes such as *CARD11*, *STAT1*,^67^ and *STAT3*^68^ can cause distinct diseases through opposing LOF/DN and GOF mechanisms, suggesting that multiple functional contexts or readouts may be necessary for accurate calibration. Generic calibration frameworks that do not account for gene mechanism leave a high proportion of *CARD11* VUS unresolved,^26,27^ highlighting the importance of mechanism-aware calibration. The complementary selective conditions of the TMD8 assay allowed us to address this challenge by calibrating LOF/DN effects under basal conditions and GOF effects under ibrutinib selection. Using these mechanism-specific calibrations, we translated quantitative functional scores into clinically interpretable evidence, enabling both reclassification of existing variants and prospective interpretation of newly identified variants in a disease specific manner.

Our study has several limitations. Although we functionally characterized thousands of variants, only selected regions of *CARD11* and *BCL10* were assayed. Another limitation concerns truncation-driven GOF mechanisms: because Cas9 cleavage occurs at both alleles, but only one allele may undergo the intended HDR event, the second allele is frequently repaired by NHEJ,^24^ which can itself introduce truncating mutations. For *BCL10,* where truncations confer GOF activity, these NHEJ-introduced alleles would be enriched by ibrutinib selection and introduce background GOF signal into both variant and synonymous reference populations, which is why we did not use the ibrutinib assay for *BCL10*. This issue should have less effect on missense-driven GOF mechanisms such as those in *CARD11*, because NHEJ is unlikely to recreate a specific GOF variant and *CARD11* truncations are LOF. Editing approaches that avoid double-strand breaks, such as base^30,69^ or prime editing,^21^ or direct overexpression of *BCL10* variants may therefore provide better resolution of truncation-driven GOF variants.

Finally, our assays primarily measure signaling changes through cell proliferation, which may not capture all possible pathogenic mechanisms.

Overall, we show that assays that separately assess disease-specific mechanisms resolve *CARD11* variant effects (GOF versus LOF) that neither the growth nor the ibrutinib assay would detect alone, and that comparing B and T cells reveals context-dependent effects. We also showed that calibrating functional scores separately by disease mechanism improves variant classification, succeeding where mechanism-agnostic calibration had previously performed poorly. Together these results establish that resolving disease mechanisms is important for functional interpretation of *CARD11* variants and outline a general strategy for calibrating functional evidence for genes with multiple genetic mechanisms for pathogenicity.

## Methods

### T cell isolation, activation, editing, and sorting

A more detailed protocol is available: https://dx.doi.org/10.17504/protocols.io.36wgqn7e3gk5/v1 Deidentified human PBMCs were acquired under informed consent from the Fred Hutch Specimen Processing and Research Cell Bank (protocol no. 3942). CD4+ T cells were isolated from PBMCs with a negative selection kit (Stem Cell Technologies, cat. no. 19052) according to the manufacturer’s suggestions. After isolation, CD4+ cells were cultured in RPMI (Gibco) containing 20% FBS (Sigma), 1% GlutaMAX (Gibco), 10 mM HEPES (Gibco), 0.1% 2-Mercaptoethanol (BME, Gibco). IL-2 (Peprotech, cat. no. 200-02) was added at 50 ng/mL. CD4+ T cells were immediately activated with Dynabeads™ Human T-Expander CD3/CD28 (Gibco) for 72 hrs. Beads were withdrawn for 16 to 24 hours to allow cells to expand before editing.

crRNA and tracrRNA (IDT) were resuspended at 100 uM and mixed at a 1:1 molar ratio. This RNA mix was heated to 95 °C for 5 minutes and left at room temperature for 30-60 minutes to cool and allow guide complexes to form. The final concentration of the guide complex in the transfection mix is 12 uM. Recombinant Cas9 (Berkeley Labs) was added to a final guide:Cas9 molar ratio of 5:1 and incubated at room temperature for 15 minutes for a final concentration.

HDR libraries (oPools from IDT containing phosphorothioate bonds between the N- and C-terminal 3 bases) were then added such that the final concentration in the transfection mix is 160 uM. Cells were resuspended in Maxcyte buffer and added to the Cas9/RNA/HDR library mix. For *BCL10* regions with poor editing, cells were pretreated for one hour with NHEJ inhibitors ART558 (Selleckchem) and AZD7648 (Selleckchem) at a final concentration of 1 µM. Cells were transfected with a Maxcyte GTX using the Expanded T Cell-1 protocol. After transfection, cells were resuspended in fresh media containing IL-2 and cultured for an additional 9 days with media changes every two to three days. IL-2 was removed from the media on day 9 to allow cells to arrest. The following day a subset of cells was collected for genomic DNA and RNA isolation. Remaining cells were labeled with CellTrace CFSE (Life Technologies, cat. no. C34554) and cultured in T cell media without IL-2. Cells were reactivated with ImmunoCult Human CD2/3/28 T cell Activator (Stem Cell Technologies, cat. no. 10970). At 72 hours, cells were sorted into the highest and lowest CFSE quartiles on an ARIA II (BD Biosciences).

Cell proliferation of C49 variants was quantified by flow cytometry as the percentage of cells that had undergone at least one division, as determined by CFSE dilution. Five independent experiments were performed on different days using cells from the same donor.

### TMD8 cell culture and editing

TMD8 cells were cultured in IMDM supplemented with L-glutamine and 25 mM HEPES (Gibco) and 10% FBS with media changes every two to three days. Cells were edited using the same Cas9/RNA/HDR complexes as described above for editing in T cells, with transfection performed using the Neon Transfection System (Invitrogen) at 1350 V, 10 ms, and 3 pulses.

Following transfection, cells were cultured for an additional 72 to 96 hours, after which a subset was collected for genomic DNA (gDNA) isolation. The remaining cells were split evenly, with one half maintained under standard culture conditions and the other treated with 50 nM ibrutinib (Selleckchem). Cells were cultured for an additional 14 days prior to gDNA extraction.

### RNA isolation and cDNA synthesis

Cell pellets were resuspended in TRIzol (Invitrogen) and stored at -20 °C until processing. RNA was extracted according to the manufacturer’s recommendations. cDNA was synthesized from the RNA with the SuperScript IV First-Strand Synthesis System (Invitrogen) according to the manufacturer’s recommendations. cDNA was sequenced in the same manner as described below for gDNA.

### gDNA extraction, amplification, and sequencing

gDNA was extracted using a Quick-DNA miniprep kit (Zymo Research). gDNA was quantified by Qubit (Invitrogen) and amplified for 20 to 22 cycles with NEBnext Ultra II Q5 master mix to generate approximately 500 to 600 bp amplicons. Samples were then purified with Agencour AMPure XP reagent (Beckman Coulter) according to the manufacturer’s protocol with a 0.9x beads to sample volume ratio. Samples were then amplified for another 6 to 7 cycles with locus-specific primers containing Illumina adaptor sequences. The amplicons were again purified with 0.9x AMPure beads and reamplified for 6 cycles with primers containing Illumina p5 and p7 sequences and a unique sample index. Amplicon libraries were verified by PAGE gel, quantified by Qubit, pooled, and paired-end sequenced on an Illumina Nextseq 2000 with XLEAP P2 or P3 300 cycle kits (Illumina).

### Immune-SGE scoring and classification for T cells

Paired-end sequencing reads were merged using PEAR (v0.9.6) with default parameters. Variant read counts from merged files were extracted with an in-house python script (https://github.com/sam-cl-dawson/variant-analysis). A custom pipeline was created with COUNTess (version 0.0.77) to determine SGE scores for each variant. For each replicate sample, variant counts were normalized to all variant counts in that sample. The ratio of normalized counts in the CFSE Lo sample to that of the CFSE Hi sample was determined, and this was normalized to the mean of the synonymous variants for that replicate. Replicates were then scaled to the difference of the median synonymous variants and median nonsense variants for that replicate. The final SGE score was then calculated as the mean of 3 replicates from a single human donor.

To classify variant functional effects, we used Python scripts to generate Gaussian mixture models (GMMs) fit to the distribution of normalized functional scores using two Gaussian components representing nonsense (functionally abnormal) and synonymous (functionally normal) variant populations. For each variant, the model calculated the probability of belonging to either the functionally abnormal or functionally normal component.

Variants with a probability of at least 95% of belonging to the functionally abnormal component were classified as functionally abnormal, whereas variants with a probability of 90–95% were classified as likely functionally abnormal. Similarly, variants with a probability of at least 95% belonging to the functionally normal component were classified as functionally normal, whereas variants with a probability of 90–95% were classified as likely functionally normal. Variants that did not meet these probability thresholds were classified as indeterminate.

To categorize variants as gain-of-function (GOF), we established a threshold corresponding to the 97.5th percentile of the synonymous variant SGE score distribution. Variants with SGE scores exceeding this threshold were classified as GOF.

### RNA to DNA abundance analysis

Variant read counts were normalized independently within each sequencing library by dividing the number of reads corresponding to each variant by the total number of variant reads in that sample. Normalized variant abundance was averaged across available RNA replicates and, separately, across up to three genomic gDNA replicates. Relative RNA abundance was calculated for each variant by dividing its mean normalized abundance in RNA by its mean normalized abundance in gDNA, and the resulting RNA ratio was log2 transformed. RNA samples collected at day 10 were preferentially used; day 3 samples were used when day 10 samples were unavailable or did not meet sequencing quality control criteria. Replicate level variant read counts are provided in **Table S4**.

### Immune-SGE scoring for TMD8 cells

SGE scores in the TMD8 growth assay were determined similarly to that described above. The ratio of normalized counts in the 14 day dmso sample to that of the pretreatment sample was determined, and this was normalized to the mean of the synonymous variants for that replicate. Replicates were then scaled to the difference of the median synonymous variants and median nonsense variants for that replicate. The final SGE score was then calculated as the mean of 3 replicates from a single human donor.

To classify variant functional effects, we used Python scripts to generate Gaussian mixture models (GMMs) fit to the distribution of normalized functional scores using two Gaussian components representing nonsense (functionally abnormal) and synonymous (functionally normal) variant populations. For each variant, the model calculated the probability of belonging to either the functionally abnormal or functionally normal component.

Variants with a probability of at least 95% of belonging to the functionally abnormal component were classified as functionally abnormal, whereas variants with a probability of 90–95% were classified as likely functionally abnormal. Similarly, variants with a probability of at least 95% belonging to the functionally normal component were classified as functionally normal, whereas variants with a probability of 90–95% were classified as likely functionally normal. Variants that did not meet these probability thresholds were classified as indeterminate.

SGE scores in the TMD8 ibrutinib assay were determined similarly to that of the TMD8 growth assay. The ratio of normalized counts in the 14 day ibrutinib sample to that of the pretreatment sample was determined, and this was normalized to the mean of the synonymous variants for that replicate. The final SGE score was then calculated as the mean of 3 replicates from a single human donor.

To categorize variants as gain-of-function (GOF), we established a threshold corresponding to the 97.5th percentile of the synonymous variant SGE score distribution. Variants with SGE scores exceeding this threshold were classified as GOF.

### Patient diagnosis and genetic sequencing

Clinical diagnosis was made by the referring immunologist. The procedures were in accordance with the ethical standards of the responsible committee on human experimentation (institutional and national) and proper informed consent was obtained.

Patient 1 was a female with a history of severe atopic dermatitis beginning in the first months of life, accompanied by recurrent ear, nose, and throat (ENT) and gastrointestinal viral infections. At two years of age, she developed acute right lobar pneumonia. The patient was subsequently diagnosed with hyper-IgE syndrome (HIES), with clinical manifestations including severe atopic dermatitis, staphylococcal, herpesvirus, and Candida infections, difficult-to-control asthma, multiple food allergies, and eosinophilic esophagitis. Sequencing identified an R920C variant in *CARD11*.

Patient 2 was a female patient presenting with recurrent fevers, hypogammaglobulinemia, and allergic manifestations, including asthma and a history of anaphylactic shock. During early childhood, she experienced two episodes of bronchopneumonia, as well as urinary tract infection, gastroenteritis, and recurrent otitis. The patient also followed a lactose-free diet following a previous episode of anaphylaxis. Sequencing identified an R920H variant in *CARD11*.

### Jurkat NFkB reporter assays

JPM50.6 and *CARD11*-KO Jurkat cells containing a stable NF-κB response element driving GFP expression were maintained in RPMI 1640 medium (Gibco) supplemented with 10% heat-inactivated FCS (Sigma/Aldrich) and 100 U/mL each of penicillin and streptomycin (Thermo Fisher Scientific). The human pUNO-*CARD11* expression vector (InvivoGen) was modified to include C-terminal 3X FLAG or V5 tags as previously described.^70^ Site-directed mutagenesis for mutant *CARD11* constructs was performed using specific primers for linear amplification using 2× Pwo DNA polymerase (Roche), followed by digestion of methylated DNA using DpnI (Thermo Fisher Scientific) or 2x PrimeStar Max (TaKaRa Bio). 3 × 10^6^ cells/cuvette were electroporated (260 V, 950 μF) with 3 μg DNA in 0.4 mL RPMI plus 10% FBS (no antibiotics) using a BTX electroporator (BTX Harvard Apparatus).Transfected cells were then incubated overnight at 37°C in 2 mL RPMI + 10% FBS (no antibiotics). Transfected cells were then stimulated with or without 1 μg/mL anti-CD3/CD28 antibodies (Becton Dickinson) for 6 hours (*CARD11*-KO Jurkat) or 24 hours (JPM50.6). GFP reporter expression was quantified on an Accuri C6+ flow cytometer (Becton Dickinson) to measure NF-κB activation in transfected *CARD11*-KO and JPM50.6 cells. Flow Cytometry data were analyzed using FlowJo software.

Remaining transfectants (∼1-2 million cell equivalents per transfection) were lysed in NP-40 lysis buffer (50 mM Tris, pH 7.4, 0.5 mM EDTA, 150 mM NaCl, 1% NP-40, 0.5% deoxycholate, complete protease inhibitor cocktail; Millipore Sigma), and insoluble material was removed by centrifugation. SDS-PAGE was used to separate lysate on 4% to 20% TRIS-glycine gels (Bio-Rad); proteins were subsequently transferred to nitrocellulose membranes and blocked (EveryBlot, Bio-Rad, Hercules, Calif). Membranes were incubated overnight with the following primary antibodies diluted in Intrepid blocking buffer (LiCOR Biosciences, Lincoln, Neb): anti-FLAG (clone M2, 1:2,000 dilution; Millipore Sigma), anti-V5 (clone D3H8Q, 1:2,000, Cell Signaling Technology, Danvers, Mass), and/or anti–β-actin (clone D6A8, 1:10,000; Cell Signaling Technology). Following 3 washes in TBS-Tween 20, membranes were incubated for 1 hour with secondary antibodies conjugated to IRDye680 or IRDye800, washed as earlier, and imaged on a LiCOR Odyssey CLx infrared imaging system (LiCOR Biosciences).

### ACMG/AMP evidence criteria for variant classification

We began by applying PVS1 to null or splice variants. For variants with detailed clinical reports, we evaluated PP1 for co-segregation and PP4 for phenotype based on updated guidelines^71^.

We also applied PS2 to confirmed de novo cases. For synonymous variants, we determined spliceAI (v1.3.1) values and assigned BP7 if the maximum spliceAI value was ≤0.1^72^. Computational evidence was incorporated using AlphaMissense^47^, CADD^45^, REVEL^46^, and MutPred2^48^. Predictor scores were converted to BP4 or PP3 evidence according to previously established predictor-specific thresholds^73,74^, with evidence strengths corresponding to the ACMG/AMP point-based framework. Scores within the indeterminate range for each predictor were not assigned computational evidence. Population allele frequencies were obtained from the Genome Aggregation Database^75^ (gnomAD, v4.1.0) and the maximum ancestry-specific allele frequency (grpmax AF) was used for filtering. Variants with grpmax AF <1×10⁻⁴ were assigned PM2_supporting. Variants with filtering allele frequencies (grpmax FAF) >5×10⁻⁴ were assigned BS1, unless the grpmax FAF exceeded 0.05, in which case BA1 was assigned. We then tallied all points for each variant and classified them as Benign (≤-7), Likely Benign (-1 to - 6), Uncertain (0 to 5), Likely Pathogenic (6 to 9), or Pathogenic (≥10).

### Calibration of functional evidence using ExCALIBR

To generate a larger dataset for ExCALIBR calibration, variant functional scores were normalized and scaled to facilitate integration with those previously reported.^24^ This approach was intended to account for potential inter-study variability arising from differences in experimental conditions, personnel, and the *CARD11* regions analyzed.

For DMSO-treated samples, synonymous and nonsense variants served as internal references. For each region and replicate, the difference between their median scores defined the replicate median distance (RMD). The median median distance (MMD) was calculated as the difference between the global medians of synonymous and nonsense reference medians across all regions and replicates. Variant scores were divided by the RMD/MMD ratio and subsequently shifted by subtracting the difference between the median scaled synonymous score and the global synonymous reference median, yielding shifted, scaled scores (sss).

For ibrutinib-treated samples, the medians of the three highest and three lowest variant scores within each region and replicate were used as upper and lower references, respectively. RMD, MMD, and scaling were calculated as described for DMSO samples using these references.

Scores were then shifted to align the upper reference medians across regions and replicates. Final variant immune-SGE scores were calculated as the mean sss across available replicates. Variants represented in multiple regions were analyzed independently. Three regions were excluded before normalization due to poor reference separation or excessive variability.

Immune-SGE scores were calibrated with ExCALIBR^27^ (v1.1.1, doi:10.5281/zenodo.23604895) using 1,000 bootstrap iterations with 100 optimization restarts each. We calibrated the growth assay and ibrutinib assays each twice: once against ClinVar P/LP and B/LB variants, and once against mechanism-matched truth set variants, where CADINS variants (growth assay) or BENTA variants (ibrutinib assay) served as the pathogenic set and B/LB variants were used as the benign set. We used gnomAD as the reference population and a synonymous variant sample to aid model fitting. Score distributions were modeled with three-component mixtures, and synonymous sample weights did not contribute to likelihood ratios or prior probabilities.

Because SGE captures splicing effects, no variants were excluded based on predicted splicing impact.

### Data availability

Lead contact: Further information and requests for resources and reagents should be directed to and will be fulfilled by the lead contact, Richard G. James.

Materials availability: Immune-SGE assay standards used for functional score calculation are available through the IGVF Consortium in the IGVF Assay Standards document at https://dx.doi.org/10.17504/protocols.io.36wgqn7e3gk5/v1. Sequences, cell lines, and other reagents generated in this study are available from the lead contact on request.

Data and code availability: Raw amplicon sequencing reads have been deposited at the IGVF Data and Administrative Coordinating Center (https://data.igvf.org/): CARD11 TMD8, IGVFDS2177LFLX; CARD11 primary T cells, IGVFDS2166HAXE; BCL10 primary T cells, IGVFDS6917KUMZ. Immune-SGE scores have been deposited in MaveDB. These datasets will be publicly released upon publication. CARD11 TMD8 immune-SGE scores are publicly available as an IGVF analysis set (IGVFDS4636UGNU; https://doi.org/10.65695/IGVFDS4636UGNU). Code used to extract variant counts from sequencing reads is available at https://github.com/sam-cl-dawson/variant-analysis. ExCALIBR (v1.1.1) is available at https://doi.org/10.5281/zenodo.23604895. All functional scores and variant classifications supporting the conclusions of this study are provided in Tables S1–S9.

## Acknowledgements

This work was supported by the National Institutes of Health: National Institute of Allergy and Infectious Diseases grant R01AI168295 (A.L.S.), and National Human Genome Research Institute grants UM1HG011969 (D.M.F., L.M.S., R.G.J.), R01HG013025 (L.M.S.), and U01HG012022 (P.R.), including administrative supplements to UM1HG011969 and U01HG012022. We thank Jeremy Stone, Yuchi Honaker, Matthew Snyder, Lara Muffley, Sarah Heidl, and the rest of the James lab for helpful discussions, technical guidance, and administrative assistance. ExCALIBR calibrations were completed in part using the Explorer Cluster, supported by Northeastern University’s Research Computing team. The opinions and assertions expressed herein are those of the authors and are not to be construed as reflecting the views of Uniformed Services University of the Health Sciences or the United States Department of Defense.

## Contributions

Conceptualization: N.D.C., R.G.J. Methodology: N.D.C., R.S., J.R.S, S.D. Software: S.D., N.M., A.F.R. Formal analysis: N.D.C., R.S., R.G.J. Investigation: N.D.C, R.S., J.R.S., B.L., S.D., N.S, S.C. Resources: C.P., P.P., G.D.M. Data Curation: N.D.C, R.S. Writing - original draft: N.D.C, R.G.J. Writing - review and editing: N.D.C., R.S., D.M.F, A.F.R, A.L.S., L.M.S, R.G.J. Visualization: N.D.C., R.S., J.R.S, R.J.

---

**Figure S1.**
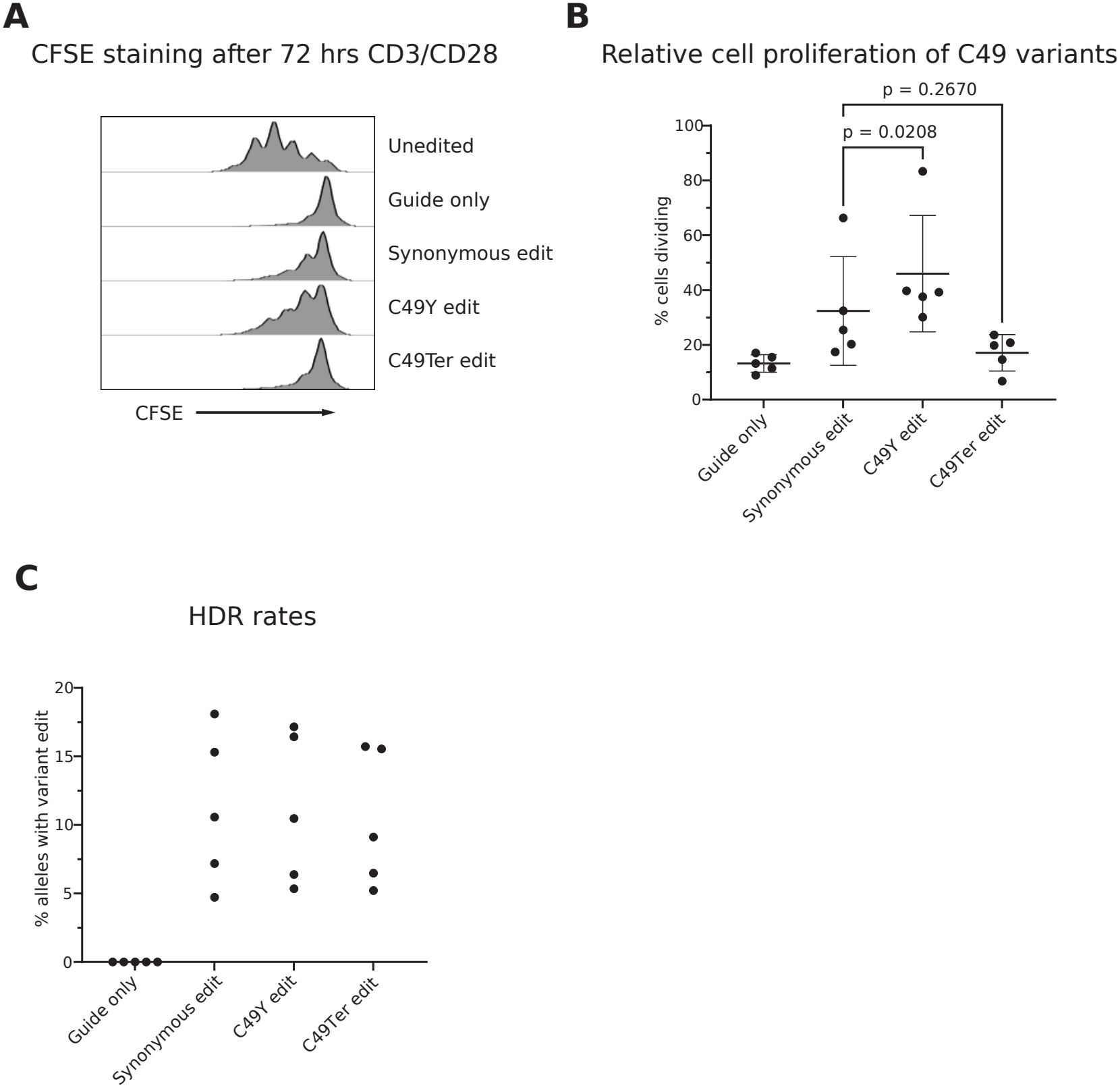
Validation of *CARD11* C49 variant editing and functional effects in primary T cells. **(A)** Representative CFSE profiles of primary T cells edited with guide only, a synonymous edit, the C49Y missense variant, or the C49Ter nonsense variant following 72 h of CD3/CD28 stimulation. **(B)** Percentage of dividing cells for each editing condition. Data represent five independent experiments performed on different days using cells from the same donor. Statistical significance was determined using one-way repeated-measures ANOVA with Dunnett’s multiple-comparisons test, comparing each variant with the synonymous control **(C)** HDR editing rates, shown as the percentage of alleles containing the intended variant edit.

**Figure S2.**
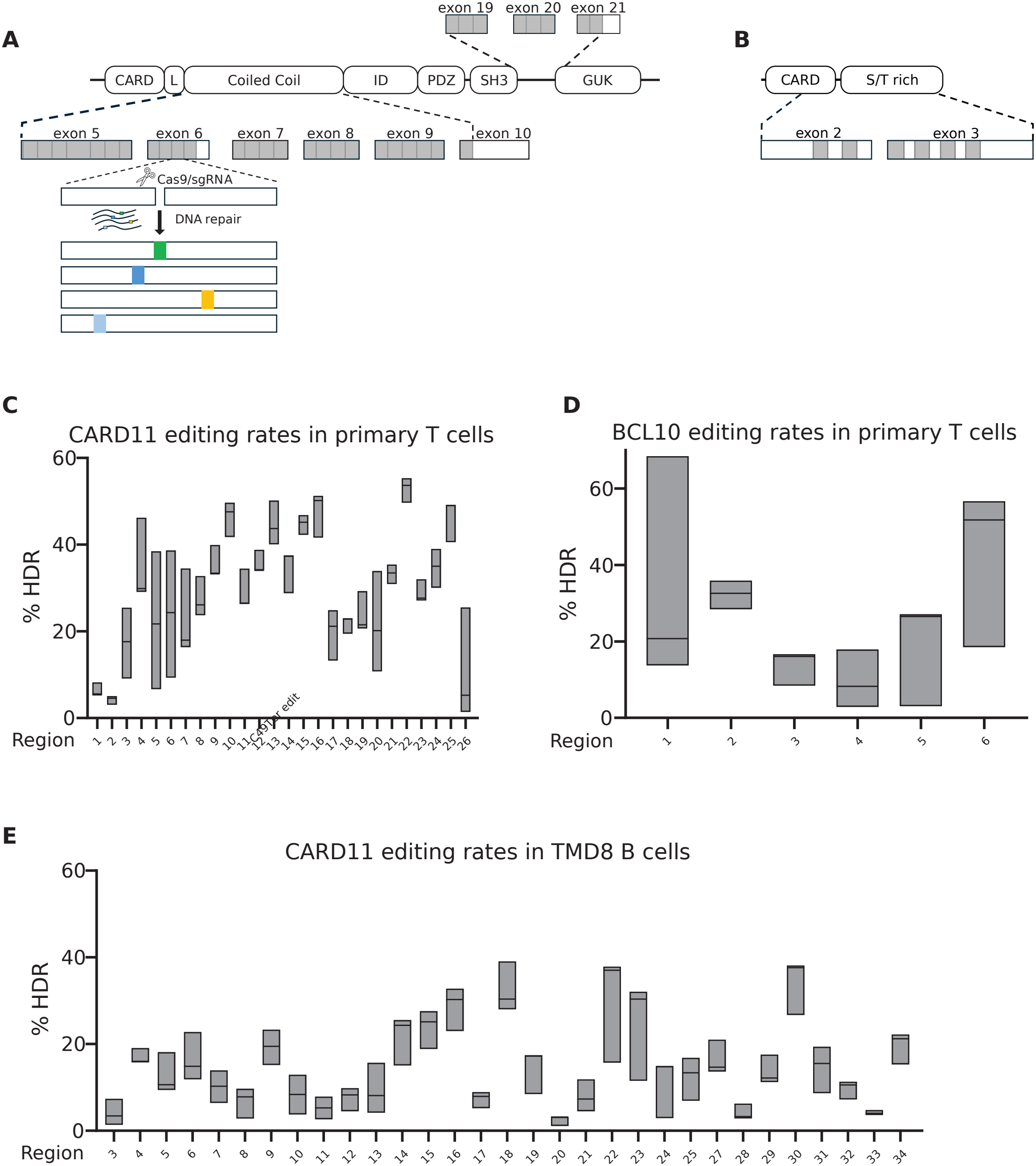
Design and editing efficiencies of *CARD11* and *BCL10* immune-SGE. **(A)** Schematic of *CARD11* protein domains and genomic regions targeted for saturation genome editing. Cas9/sgRNA-mediated cleavage and homology-directed repair (HDR) were used to introduce variants across the indicated regions shaded in gray. **(B)** Schematic of the *BCL10* protein and targeted genomic regions shaded in gray. **(C)** HDR editing rates for individual *CARD11* regions in primary T cells. **(D)** HDR editing rates for individual *BCL10* regions in primary T cells. **(E)** HDR editing rates for individual *CARD11* regions in TMD8 B cells.

**Figure S3.**
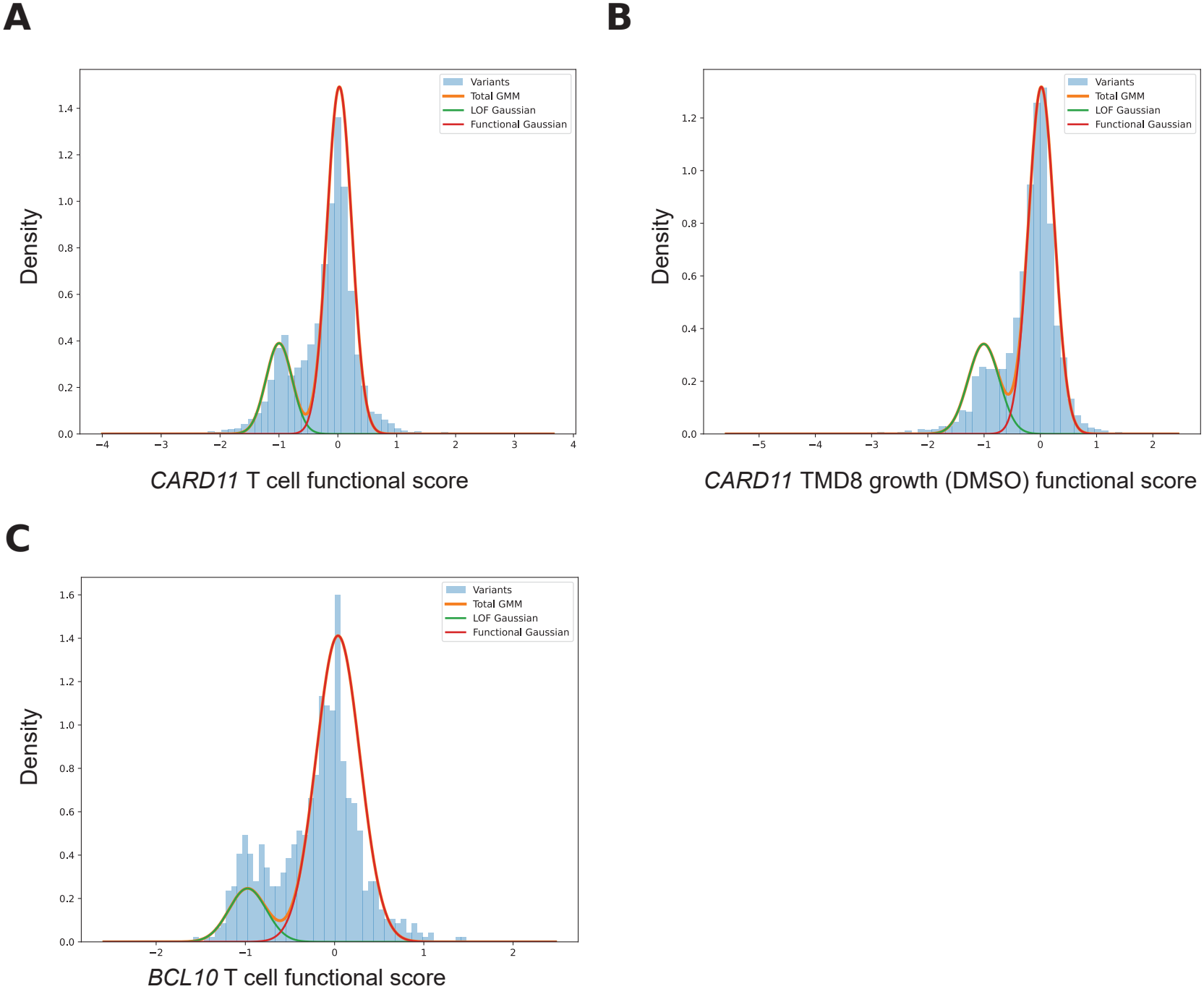
Gaussian mixture models of immune-SGE functional scores. Histograms show the distribution of functional scores for all assayed variants, and overlaid curves show the Gaussian mixture model (GMM) fit using synonymous and nonsense variants. **(A)** GMM of *CARD11* variants in the primary T-cell assay. **(B)** GMM of *CARD11* variants in the TMD8 growth assay. **(C)** GMM of *BCL10* variants in the primary T-cell assay.

**Figure S4.**
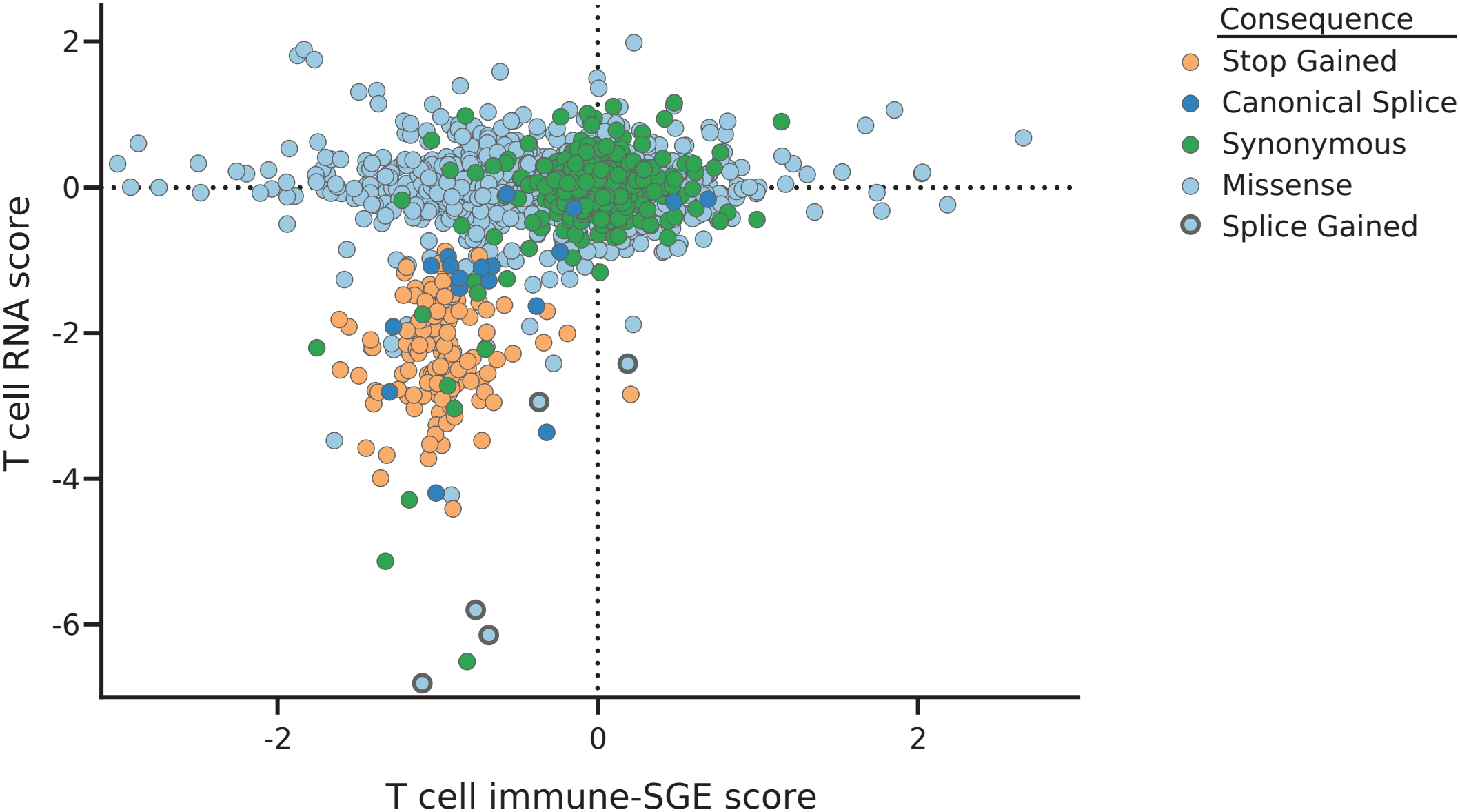
Comparison of *CARD11* immune-SGE scores with RNA scores in T cells. Comparison of *CARD11* variant functional scores obtained from the T-cell immune-SGE assay and T-cell RNA-based analysis. Each point represents an individual variant. Dotted lines indicate a functional score of zero for each assay. Variant types are colored as indicated.

**Figure S5.**
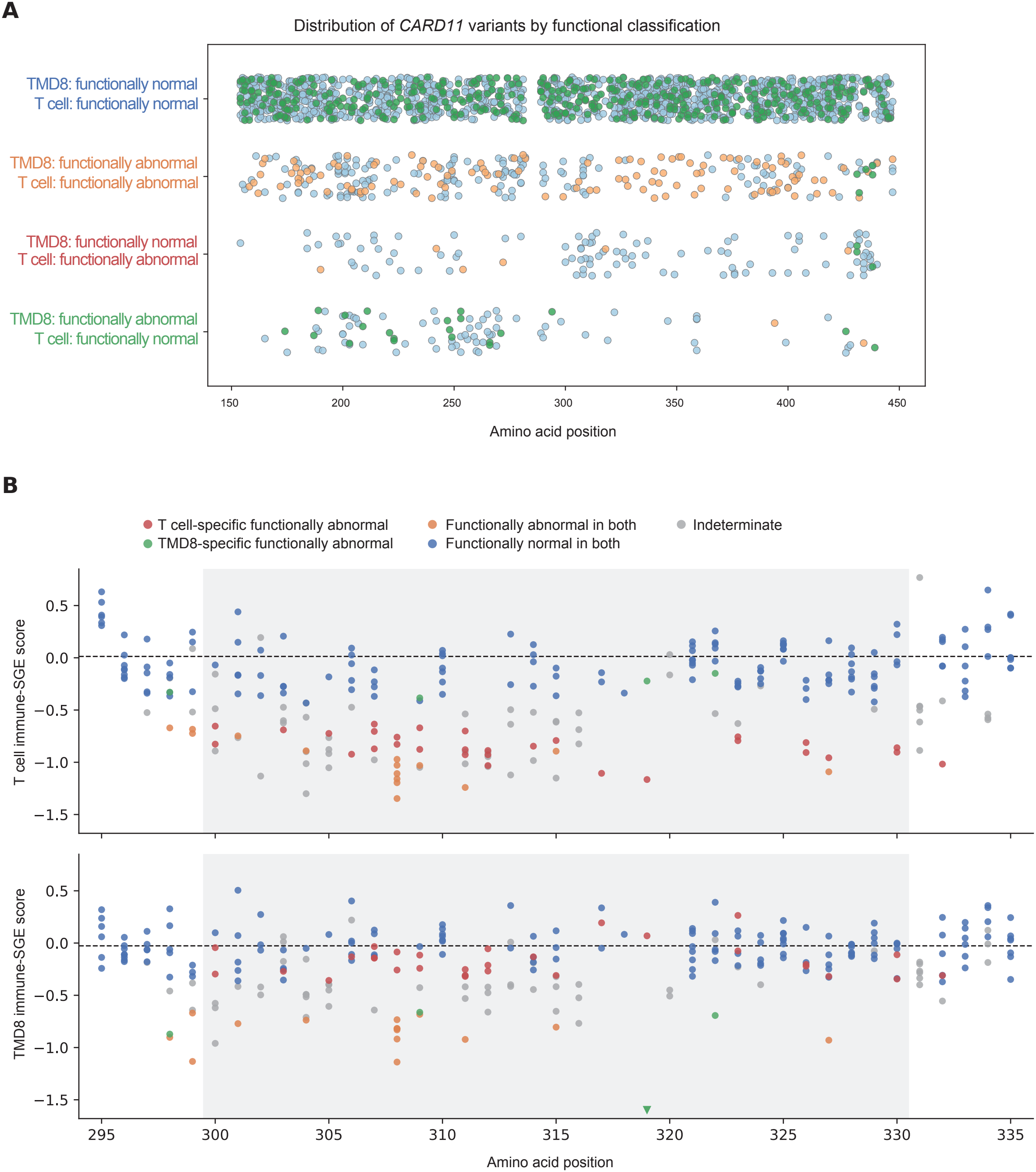
T cell-specific functionally abnormal missense variants cluster at residues 300–330. **(A)** Distribution of *CARD11* variants across the coiled-coil domain according to their functional classifications in the two cell models. Variants are grouped as indicated and plotted by *CARD11* amino acid position. **(B)** SGE scores for *CARD11* missense variants at residues 295–335 in the primary T cell assay (top) and the TMD8 growth assay (bottom). Variants are colored by classification across the two assays: functionally normal in both, functionally abnormal in both, functionally abnormal in T cells only, functionally abnormal in TMD8 cells only, or indeterminate. The dashed line indicates the median score of synonymous variants in each assay. Shading marks residues 300–330, where 29 of 187 missense variants (15.5%) were functionally abnormal in T cells only, compared with 73 of 1,671 (4.4%) elsewhere in the assayed region (chi-square p = 2.3 × 10⁻¹⁰). Triangles indicate variants with scores below −1.6, plotted at the axis limit.

**Figure S6.**
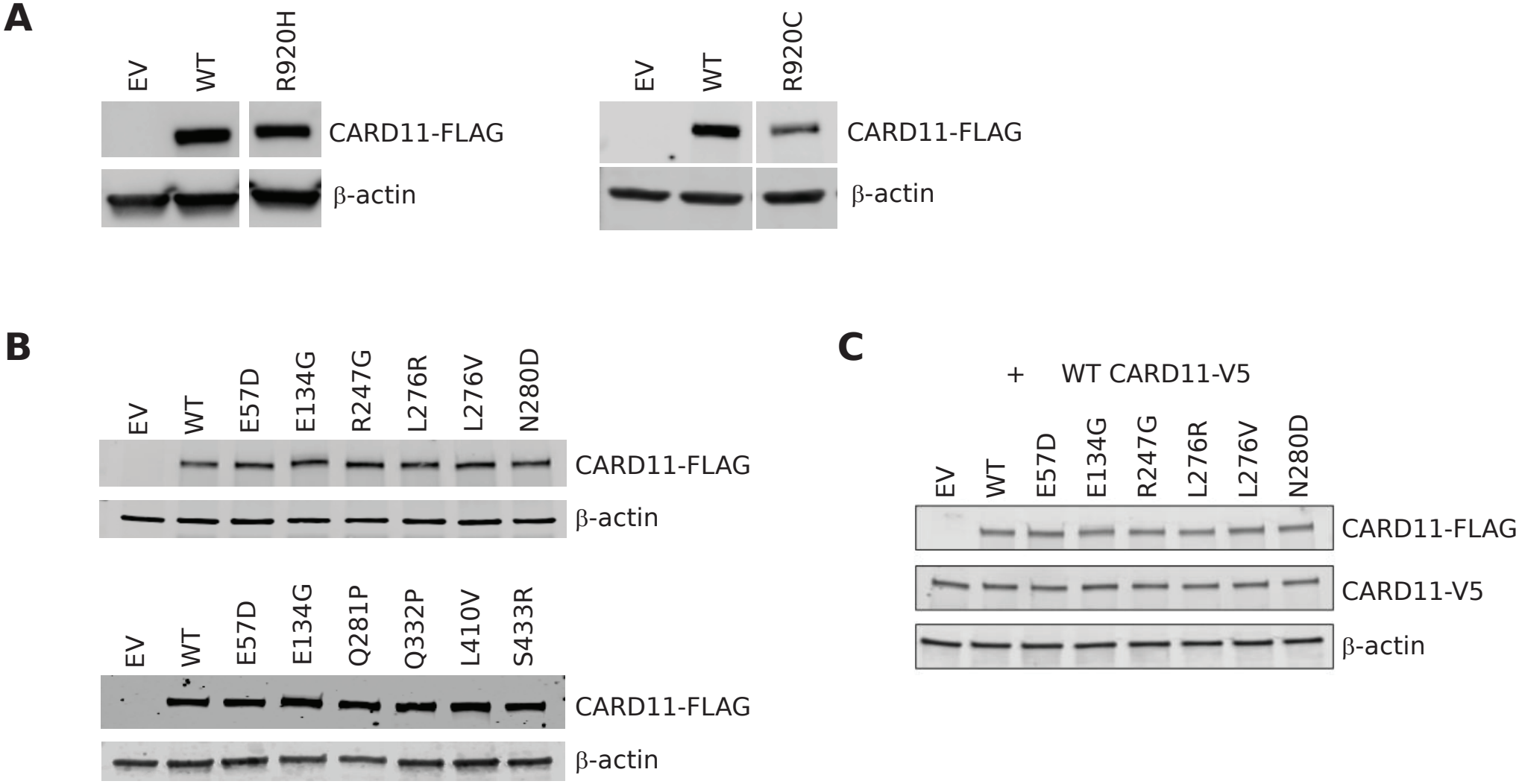
Expression of CARD11 variants used for functional validation. **(A)** Western blot of CARD11 variants from figure 2E and 2F. **(B)** Western blots of CARD11 variants from figure 5B and 5C. **(C)** Western blots of CARD11 variants from figure 5D and 5E.

**Figure S7.**
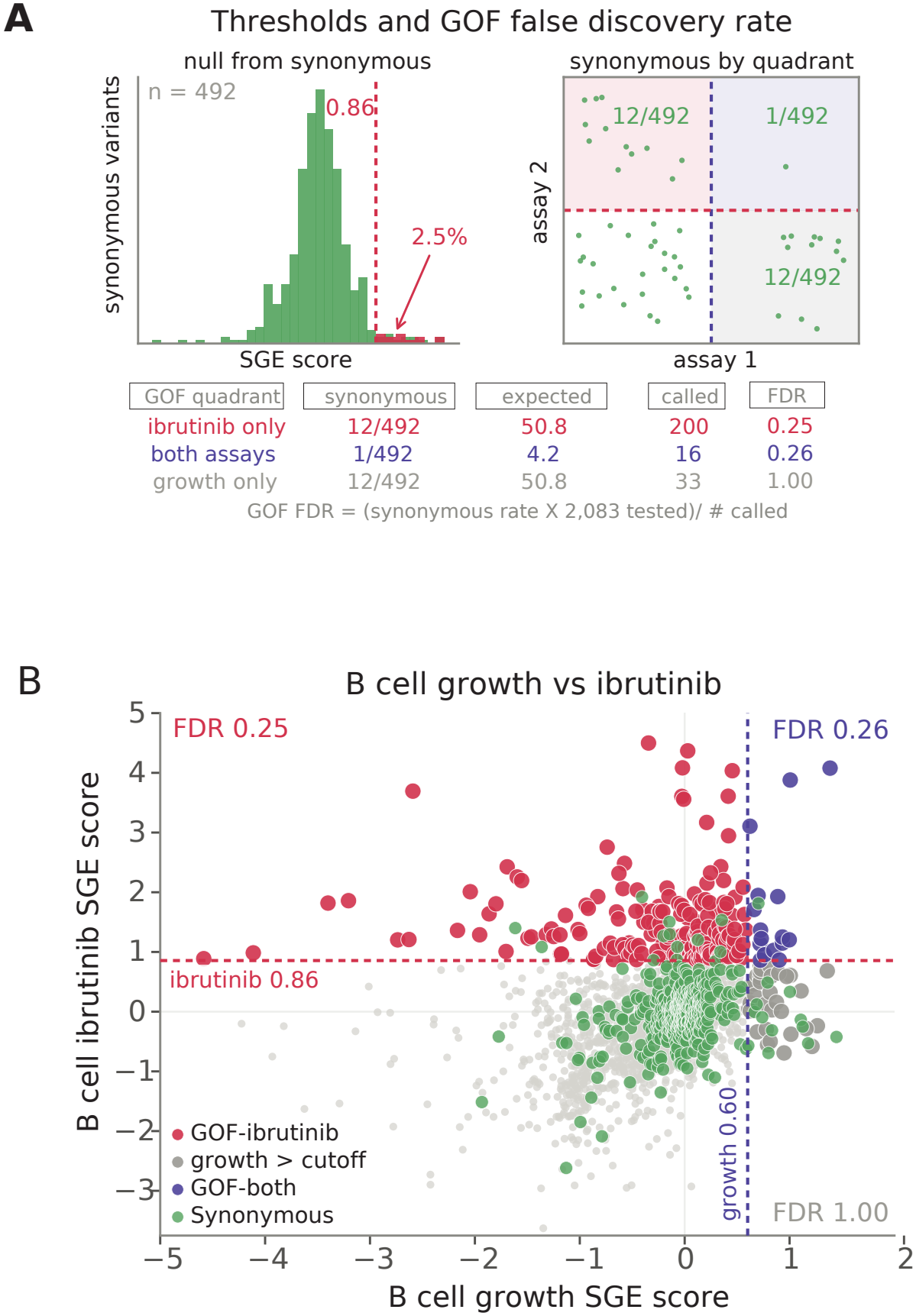
Estimation of false discovery rates for GOF calls. **(A)** Schematic of the false discovery rate (FDR) calculation, shown here for the TMD8 growth and ibrutinib assays. The null distribution is the SGE scores of synonymous variants, and each assay’s GOF threshold is the 97.5th percentile of that distribution (ibrutinib 0.86 shown; 2.5% of synonymous variants exceed it). Synonymous variants are counted in each quadrant defined by the two thresholds. The expected number of false calls in a quadrant is the fraction of synonymous variants in that quadrant multiplied by the 2,083 non-synonymous variants tested, and FDR is the expected number divided by the number of variants called (capped at 1). Ibrutinib only: 12/492 synonymous variants, 50.8 expected, 200 called, FDR 0.25. Both assays: 1/492, 4.2, 16, 0.26. Growth only: 12/492, 50.8, 33, 1.00. The same procedure was applied to the T cell and ibrutinib assays (Figure 4B). **(B)** Comparison of TMD8 growth and ibrutinib immune-SGE scores. Dashed lines indicate the GOF thresholds (growth 0.60, ibrutinib 0.86). Variants are colored as GOF in the ibrutinib assay only (red), in both assays (blue), or in the growth assay only (gray); synonymous variants are green and all other variants light gray. The FDR for each quadrant is indicated.

**Table S1.** *CARD11* immune-SGE in primary human CD4+ T cells.

**Table S2.** *BCL10* immune-SGE in primary human CD4+ T cells.

**Table S3.** *CARD11* immune-SGE in TMD8 lymphoma cells.

**Table S4.** *CARD11* mRNA and gDNA variant counts.

**Table S5.** *CARD11* variants scored in all assays: primary T cell, TMD8 growth, and TMD8 ibrutinib.

**Table S6.** Combined *CARD11* dataset used for ExCALIBR calibration.

**Table S7.** ExCALIBR calibration of *CARD11* variants.

**Table S8.** ACMG/AMP evidence assessment and suggested reclassification of *CARD11* ClinVar SNVs.

**Table S9.** Prospective classification of the 3,432 *CARD11* SNVs in the combined immune-SGE dataset.

